# K-Nexus predicts perturbation-responsive single-cell expression distributions through gene-to-cell AI modeling

**DOI:** 10.64898/2026.12.15.774442

**Authors:** Zihan Zhao, Bingrui Li, Akane Sano, Raghu Kalluri

**Author notes:** Corresponding author Raghu Kalluri, MD, PhD.

## Abstract

Predicting transcriptional responses to unseen genetic perturbations could reduce experimental screening, but generalization across perturbations and cellular contexts remains challenging because sparse response signals are obscured by non-responsive genes and single-cell measurements are heterogeneous and unpaired. Here we introduce K-Nexus, a hierarchical gene-to-cell framework for predicting post-perturbation transcriptomic distributions. K-Nexus integrates regulatory and functional knowledge through graph-based encoding, aggregates expression-modulated gene representations using multi-head attention, and applies a response-weighted distributional objective to emphasize perturbation-induced changes. Across six single-cell perturbation datasets, K-Nexus improved recovery of differentially expressed genes and their expression distributions relative to eight comparators, with the most consistent gains in distributional metrics focused on perturbation-responsive genes. In a previously unseen cell line, K-Nexus outperformed competing methods after adaptation using control cells alone, without target-cell-line perturbation responses, and improved further after fine-tuning on only 5% of available perturbations. In a retrospective melanoma–T-cell co-culture screen, K-Nexus-derived features enriched experimentally supported immune-evasion perturbations, recovered the validated regulators *CD58, STAT1* and *JAK1*, and nominated *CCT3* for prospective validation. These results establish response-aware distributional learning as an effective approach for predicting single-cell perturbation responses across cellular contexts and prioritizing candidates for experimental investigation.

## Introduction

Understanding how cells respond to genetic perturbations is critical for functional genomics and therapeutic discovery. Recent advances in clustered regularly interspaced short palindromic repeats (CRISPR)-based perturbation technologies^1^ and single-cell RNA sequencing^2^ have enabled systematic measurement of transcriptional responses at single-cell resolution. However, the space of possible perturbations, perturbation combinations and cellular contexts greatly exceeds what can be characterized experimentally. Computational models of perturbation responses could therefore expand the searchable perturbation space, prioritize experiments and support the investigation of cellular responses in contexts for which perturbation data are limited^3^. Yet reliable generalization to both unseen perturbations and previously unseen cellular contexts remains a major challenge.

Two properties of single-cell perturbation data make this problem particularly difficult. First, perturbation-responsive signals are often sparse relative to the full transcriptome, with biologically meaningful responses concentrated in a relatively small subset of responsive genes against a large background of unchanged expression. Consequently, models optimized for full-transcriptome reconstruction can be dominated by background expression, resulting in accurate mean-level predictions but poor recovery of the expression shifts induced by perturbation (**Figure 1A**). Second, single-cell perturbation measurements are heterogeneous and inherently unpaired^4, 5^. Cells exposed to the same perturbation can differ in response magnitude or occupy distinct post-perturbation states, and the same cell generally cannot be measured both before and after perturbation. Perturbation-response prediction is therefore fundamentally a distributional problem, requiring models to recover populations of post-perturbation cell states rather than only an average expression profile or an assumed cell-to-cell correspondence.

**Figure 1.**
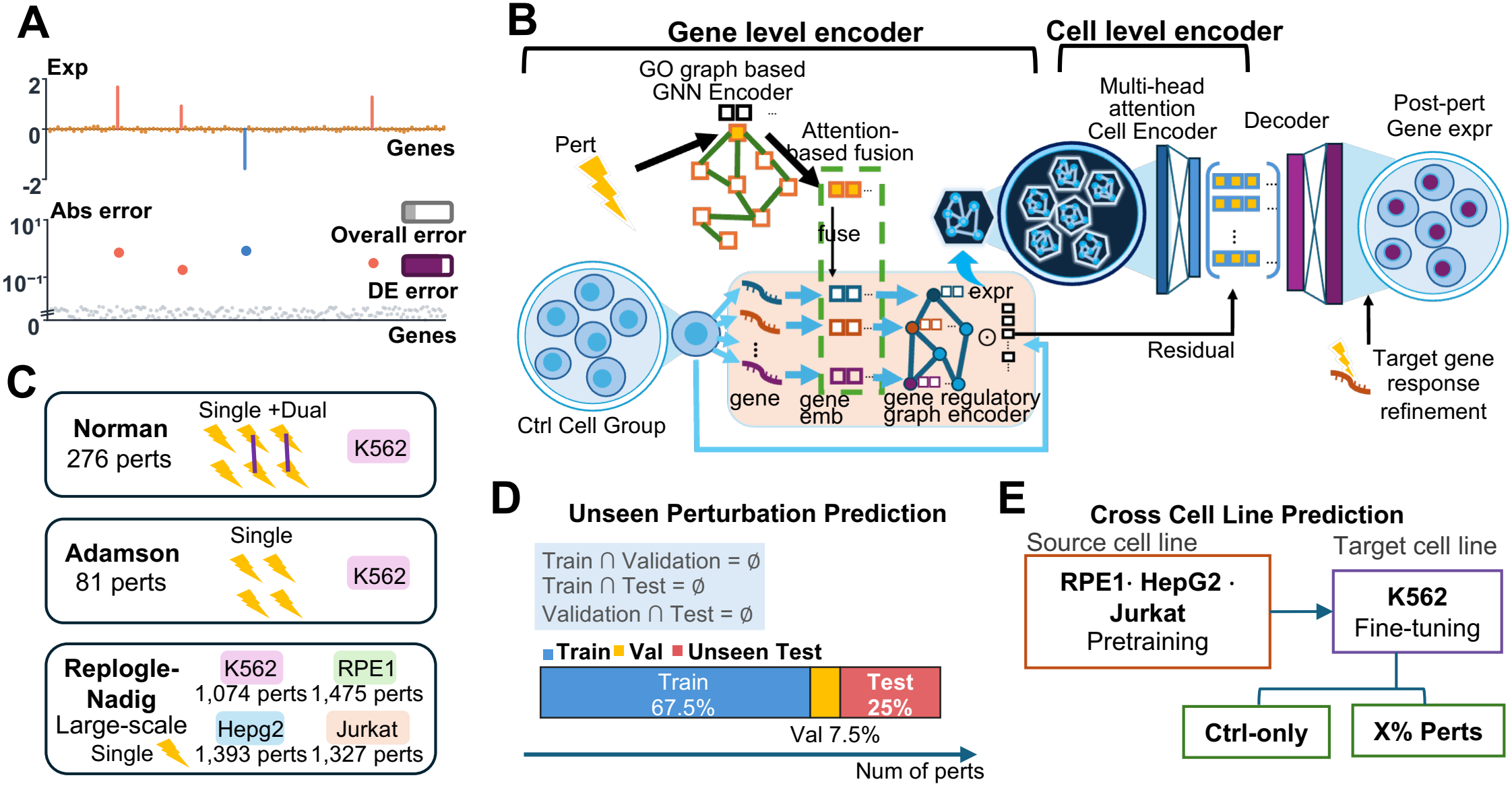
Overview of the K-Nexus framework and experimental settings for perturbation-response prediction. A, The challenge of predicting perturbation-responsive expression changes. The large number of unchanged genes can dilute sparse perturbation-response signals, resulting in low overall prediction error but higher error for differentially expressed (DE) genes. **B,** Overview of the K-Nexus framework. We adopt a group-based training strategy to model perturbation responses at the cell-population level. Gene embeddings are fused with perturbation embeddings updated by a Gene Ontology (GO)-based graph neural network (GNN) encoder and subsequently propagated through a prior regulatory graph to incorporate gene–gene interactions. The resulting representations are modulated by control-state expression values to produce cell-specific, gene-level embeddings. A multi-head attention cell encoder aggregates these embeddings into a compact cell-level representation, which is decoded to predict post-perturbation gene expression. **C,** Datasets used for evaluation. Norman contains single- and double-gene perturbations in the K562 cell line. Adamson contains single-gene perturbations and represents a relatively small-scale dataset in the K562 cell line. Replogle-Nadig comprises four cell lines (K562, RPE1, HepG2, and Jurkat), enabling large-scale perturbation prediction and cross-cell-line adaptation studies. **D,** Unseen-perturbation prediction setting. Perturbations were divided into training (67.5%), validation (7.5%), and test (25%) sets, with no overlap in conditions across the splits. **E,** Cross-cell-line adaptation setting. K-Nexus was jointly trained on the RPE1, HepG2, and Jurkat datasets and subsequently fine-tuned on the held-out K562 cell line using either control cells alone or a subset of target-cell-line perturbations.

Existing methods have advanced perturbation response prediction, but jointly capturing heterogeneous cellular responses and emphasizing perturbation-responsive genes remains challenging^6, 7^. Many models optimize reconstruction over the full transcriptome, allowing the large number of unchanged genes to dominate the learning signal and dilute sparse perturbation effects. Architecturally, competitive models often operate directly on high-dimensional gene-wise representations^8, 9^, which preserve gene-specific information but do not explicitly summarize coordinated perturbation responses at the cell level. Meanwhile, although distribution-aware objectives have been explored^4, 5^, they are often applied uniformly across genes and not explicitly aligned with perturbation-responsive gene programs. Consequently, accurately recovering perturbation-responsive distribution shifts remains challenging.

Here we introduce K-Nexus, a response-aware gene-to-cell framework for predicting post-perturbation single-cell transcriptomic distributions. K-Nexus first encodes perturbation-conditioned information at the gene level, modeling regulatory interactions that govern how perturbations propagate through the transcriptome using graph-based representations (**Figure 1B**). An attention-based cell encoder then aggregates these gene-level representations into compact cell-level embeddings, encouraging the model to focus on informative response patterns. To emphasize biologically meaningful response signals, we combine response-aware gene weighting with group-based distributional training, which collectively reduce the dominance of non-responsive genes while accounting for cellular heterogeneity. Together, these design choices enable more accurate recovery of perturbation-responsive expression shifts and responsive gene program distributions, leading to improved generalization to unseen perturbations.

We evaluated K-Nexus across six single-cell perturbation benchmarks and demonstrated its ability to recover the expression distributions of differentially expressed genes (**Figure 1C–D**). We further assessed cross-cell-line adaptation through fine-tuning on a previously unseen cell line with limited perturbation data (**Figure 1E**). Finally, we investigated its downstream utility in a retrospective melanoma–T-cell co-culture screen by using K-Nexus-derived transcriptional responses to prioritize perturbations associated with resistance to T-cell-mediated killing. This analysis was designed to test whether the framework could recover established immune-evasion regulators while nominating new candidates, including *CCT3*, for prospective experimental validation.

## Results

### K-Nexus improves prediction of perturbation-responsive expression distributions

We evaluated K-Nexus across six datasets: Norman^10^, Adamson^11^, Replogle-K562^12^, Replogle-RPE1^12^, Nadig-HepG2^13^, and Nadig-Jurkat^13^ (**Figure 1C**). These datasets cover multiple cell lines, perturbation types, and data sizes, allowing us to evaluate model performance across diverse biological contexts. To evaluate generalization to unseen perturbations, we partitioned each dataset at the perturbation level, holding out 25% of perturbations for testing and dividing the remaining perturbations between training and validation at a 9:1 ratio. Thus, no perturbation represented in the validation or test set was included in model training (**Figure 1D**).

We compared K-Nexus with six perturbation-response prediction models, including GEARS^8^, scGPT^9^, STATE^4^, compositional perturbation autoencoder (CPA)^14^, single-cell distributional flow matching (scDFM) model^5^, and TxPert^15^. We additionally included the control mean and perturbation mean as reference predictors.

Transcriptome-wide metrics can be dominated by non-informative predictions over independent experimental measurements of the same perturbation^16^. We therefore prioritize differential expression (DE**)-**focused metrics to evaluate perturbation-specific transcriptional responses.

Specifically, we use maximum mean discrepancy (MMD) computed over the top 20 differentially expressed genes (DE MMD@20) to assess agreement between predicted and observed expression distributions across the responsive genes, DE mean squared error (DE MSE@20) to quantify error in their predicted mean expression changes, DE Pearson Delta to assess the agreement in expression changes relative to control, and differentially expressed gene (DEG) Recovery@50 to assess recovery of observed differentially expressed genes. We additionally report full-transcriptome MMD to evaluate agreement across the complete modeled expression space.

K-Nexus shows its most consistent advantage in DE MMD@20, achieving the lowest mean value across all six datasets (**Figure 2A**). Compared with the best-performing competing model within each dataset, K-Nexus reduced DE MMD@20 by 28.3% on Replogle-K562, from 0.4773 to 0.3421, and by 25.1% on Adamson, from 0.4505 to 0.3375. K-Nexus also reduced DE MSE@20 by 33.3% on Replogle-K562 relative to scGPT, from 0.1523 to 0.1016, and by 15.4% on Norman relative to scDFM, from 0.1920 to 0.1624, indicating improved accuracy in DE-gene expression prediction. On Norman, it also increased DEG Recovery@50 from 0.1430 for STATE, the strongest baseline, to 0.2769, approximately doubling the recovery rate. For DE Pearson delta, K-Nexus achieved the best mean performance on five datasets and the second-best performance on HepG2. Together, these results demonstrate the ability of K-Nexus to recover perturbation-responsive expression distributions while improving prediction accuracy for responsive genes. K-Nexus also achieved better mean performance than both the control-mean and perturbation-mean references in all 30 comparisons across the six datasets and five plotted metrics. On Replogle-K562, it reduced DE MMD@20 by 44.5% relative to perturbation mean, from 0.6162 to 0.3421, and by 47.1% relative to control mean, from 0.6472 to 0.3421. Subgroup analysis on Norman further showed competitive performance across single- and double-gene perturbations (**Supplementary Figure 1A**).

**Figure 2.**
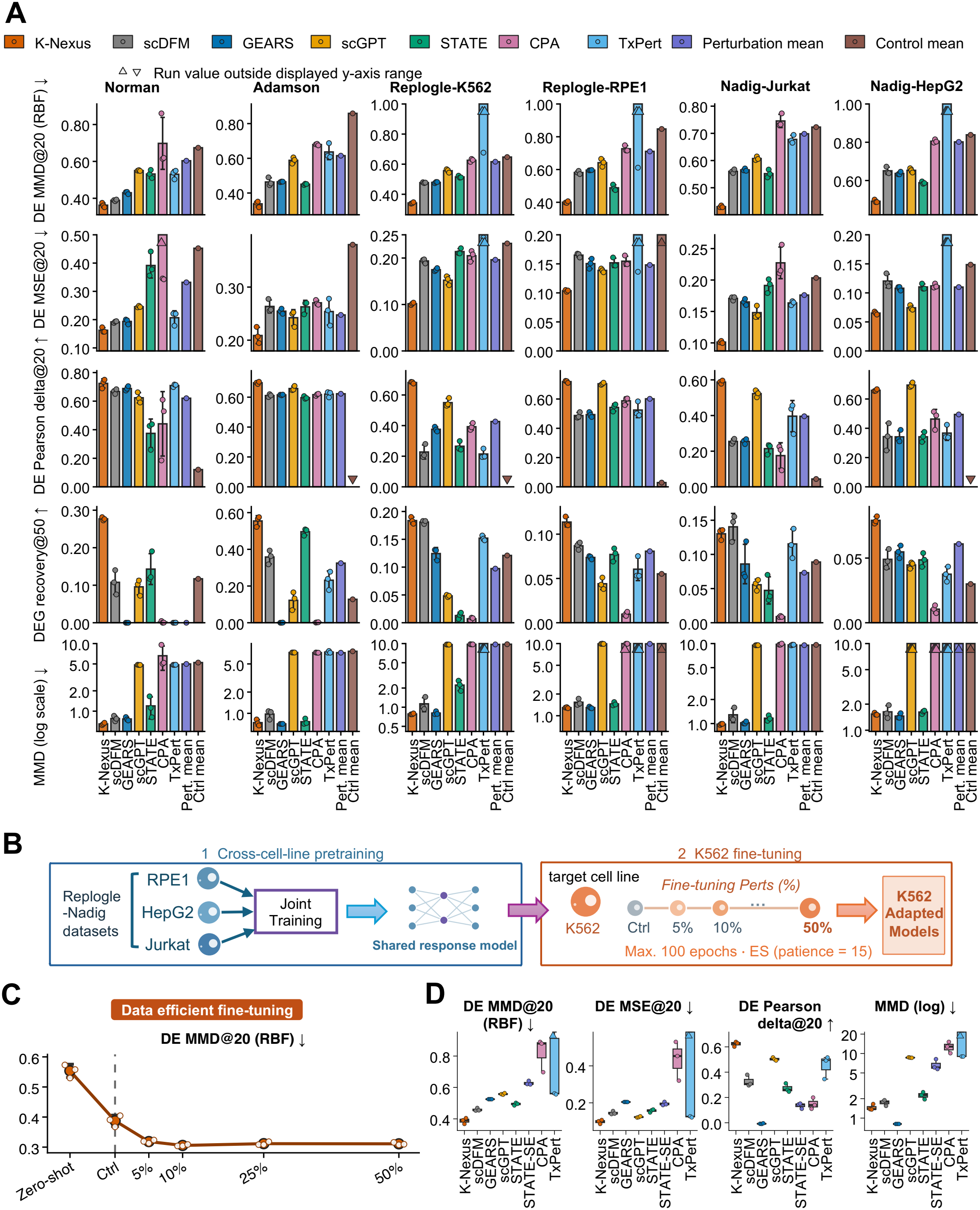
Unseen perturbation prediction and cross-cell-line adaptation performance. A, Benchmarking against state-of-the-art perturbation-response prediction models on unseen perturbations across three independent random training seeds. K-Nexus achieved strong overall performance across the evaluated datasets in terms of differentially expressed (DE) gene maximum mean discrepancy (MMD@20) using a radial basis function (RBF) kernel, DE mean squared error (DE MSE@20), DE pearson delta@20, differentially expressed gene (DEG) Recovery@50, and full-transcriptome MMD. **B,** Cross-cell-line adaptation workflow. K-Nexus was jointly trained on RPE1, HepG2, and Jurkat cells, followed by fine-tuning on the held-out K562 cell line using either control cells alone or 5%, 10%, 25%, or 50% of the available perturbations. Fine-tuning was performed for a maximum of 100 epochs, with an early-stopping patience of 15 epochs. **C,** Data-efficient fine-tuning result. Fine-tuning using varying proportions of K562 perturbation data. K-Nexus achieved performance approaching the best observed results using only approximately 10% of the available perturbations. **D,** Control-only fine-tuning. Fine-tuning using only control cells from K562, where K-Nexus achieved the best or second-best performance across all evaluated metrics.

The full-transcriptome MMD results further show that K-Nexus achieves the lowest mean values on four of the six datasets (**Figure 2A**). On Norman, K-Nexus reduces MMD by 15.5% compared with GEARS, the strongest baseline, from 0.7663 to 0.6472. On Nadig-Jurkat, it reduces MMD by 4.0% relative to GEARS, from 1.0226 to 0.9819. These results suggest that the advantages of K-Nexus extend beyond DE genes to the overall expression distributions of perturbed cells across multiple datasets. Results for complementary evaluation metrics are shown in **Supplementary Figure 1B**.

### K-Nexus generalized to an unseen cell line with limited target-cell-line perturbation data

We next evaluated whether K-Nexus could generalize to a cellular context excluded from initial training and how much target-cell-line data were required for adaptation. We trained K-Nexus jointly on the perturbation data from RPE1, HepG2, and Jurkat cells, and treated K562 as the unseen target cell line. We then evaluated two adaptation settings: fine-tuning using K562 control cells alone and fine-tuning using progressively larger subsets of K562 perturbations (**Figure 2B**). This design allowed us to distinguish adaptation to the baseline transcriptional state of a new cell line from adaptation using cell-line-specific perturbation responses.

Fine-tuning using only K562 control cells reduced DE MMD@20 from 0.5536 before adaptation to 0.3875 after adaptation (**Figure 2C**), substantially improving prediction performance. Under the same control-only adaptation setting, K-Nexus achieved the best or second-best performance across the evaluated metrics compared to the comparator models (**Figure 2D**). These results indicate that control-state expression alone can partially align the model with the transcriptional context of an unseen cell line, even in the absence of target-cell-line perturbation responses during fine-tuning. Comparison with simple baselines further showed that K-Nexus consistently achieved lower DE MMD@20 than both the perturbation-mean and control-mean baselines across adaptation settings (**Supplementary Figure 2**). Across the control-only and 5–50% perturbation-based adaptation settings, K-Nexus reduced DE MMD@20 by 14.4–33.7% relative to the perturbation-mean baseline and by 41.7–54.8% relative to the control-mean baseline. K-Nexus also achieved lower DE MSE@20 than both reference baselines after fine-tuning on 5% of the available K562 perturbations and slightly outperformed the perturbation-mean baseline on DE Pearson delta@20 after fine-tuning on 10% (0.7862 versus 0.7858).

We next assessed whether a limited number of K562 perturbations could further improve the adaptation. Fine-tuning with 5% of the available K562 perturbations reduced DE MMD@20 from 0.3875 under control-only adaptation to 0.3185, representing a further 17.8% reduction in error and a 42.5% reduction relative to the unadapted model (**Figure 2C**). Increasing the proportion of K562 perturbations to 10% further reduced DE MMD@20 to 0.3056. Using additional perturbations yielded no further improvement in this metric, indicating that K-Nexus approached its lowest observed DE MMD@20 with 10% of the available target-cell-line perturbations. Together, these results show that K-Nexus supports data-efficient adaptation to an unseen cell line, with substantial improvement obtained from a limited amount of cell-line-specific perturbation data.

### K-Nexus predictions recapitulate perturbation-responsive distributional shifts

To qualitatively assess the recovery of perturbation-responsive cellular shifts, we jointly embedded control cells, experimentally observed perturbed cells, and predictions from all evaluated methods using uniform manifold approximation and projection (UMAP) (**Figure 3A**). A single embedding was fitted to the combined expression profiles for each displayed perturbation, ensuring that all observed and predicted cell populations were represented in the same visualization space.

**Figure 3.**
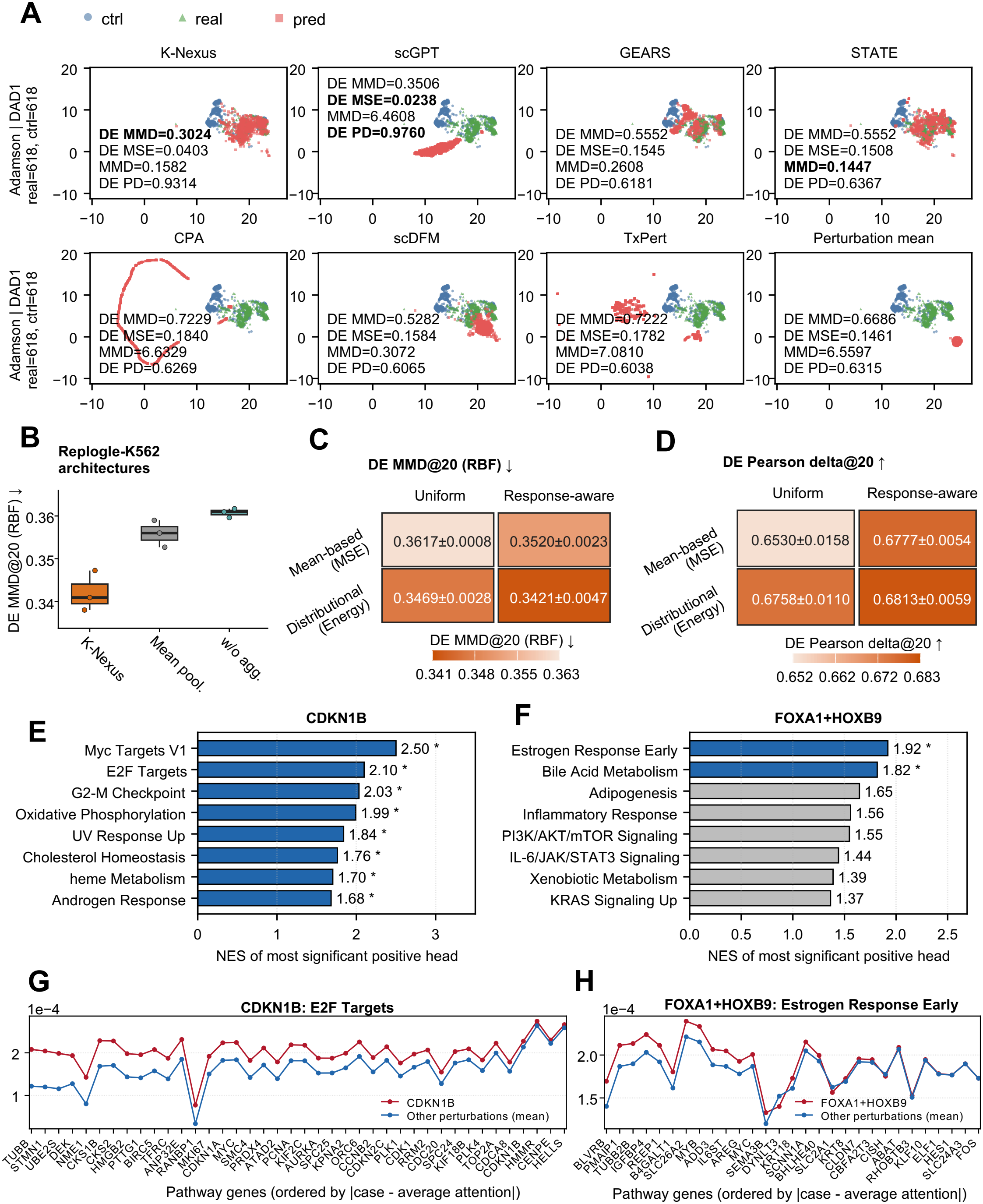
Distributional prediction, model ablation, and biological analysis of learned attention patterns. A, Uniform manifold approximation and projection (UMAP) visualization of control cells, ground-truth perturbed cells, and model predictions. UMAP embeddings were computed jointly across all cell groups and model predictions in a shared visualization space. K-Nexus predictions show closer overlap with the ground-truth perturbed-cell distributions. **B–D,** Ablation analyses of the K-Nexus aggregation architecture, training objective and response-aware gene weighting across three seeds. **B,** Box plots comparing DE MMD@20 (RBF) for K-Nexus, mean pooling (Mean pool.) and removal of the cell-level aggregator (w/o agg.) on Replogle-K562. Both ablations increase DE MMD@20. **C, D,** Factorial ablations of the training-objective strategy. Rows compare mean-based MSE and distributional energy objectives; columns compare uniform and response-aware gene weighting. Cells show mean ± s.d. across three seeds. Distributional training with response-aware weighting achieves the lowest DE MMD@20 (**C**) and highest DE Pearson delta@20 (**D**). Darker orange indicates better performance. **E–H,** Biological analysis of learned attention patterns under *CDKN1B* and *FOXA1+HOXB9* perturbations. **E-F,** Hallmark gene set enrichment analysis (GSEA) of gene-level residual attention scores for *CDKN1B* (**E**) and *FOXA1+HOXB9* (**F**). Residual attention scores were calculated by subtracting the mean attention across perturbation conditions from the attention scores for each selected perturbation. The eight top-ranked enriched Hallmark gene sets are shown, with normalized enrichment scores (NES) from the attention head with the strongest enrichment. Asterisks indicate gene sets that met the specified significance criteria. **G,** Comparison of gene-level attention scores for E2F Targets genes under *CDKN1B* perturbation versus the average across perturbations. **H,** Comparison of gene-level attention scores for Estrogen Response Early genes under *FOXA1+HOXB9* perturbation versus the average across perturbations.

We selected a representative perturbation for which K-Nexus achieved the lowest DE MMD@20 but did not outperform competing methods across all other metrics. For this perturbation, K-Nexus predictions occupied regions of the UMAP space that overlapped with the experimentally observed perturbed-cell populations and were shifted away from the corresponding control populations (**Figure 3A**). In contrast, scGPT predictions appear separated from both control and ground-truth perturbed cells, whereas GEARS predictions remain closer to the control distribution. These visual patterns are consistent with the quantitative DE MMD@20 results, in which K-Nexus more accurately recovered expression distributions across perturbation-responsive genes.

Notably, STATE and GEARS achieved a lower full-transcriptome MMD than K-Nexus but showed poorer alignment with the observed response in UMAP space (**Figure 3A; Supplementary Figure 3A**). This observation shows how transcriptome-wide agreement can coexist with incomplete recovery of a perturbation-associated shift when most genes change little between control and perturbed states. The UMAP examples therefore provide a qualitative complement to the DE-focused metrics, supporting the use of response-aware evaluation to distinguish recovery of perturbation-induced changes from reconstruction of the broader transcriptomic background. Additional perturbation examples are shown in **Supplementary Figure 3**.

### Gene-to-cell aggregation improves perturbation-response prediction

To assess the contributions of cell-level encoding and attention, we compared the full model with variants that either removed the cell-level encoder or replaced attention-based aggregation with mean pooling. All variants retained the target-gene correction branch and used the same response-aware weighted energy objective. On Replogle-K562, removing the cell-level encoder increased DE MMD@20 by 5.46% and DE MSE@20 by 9.83%, while decreasing DE Pearson delta@20 by 5.04% relative to the full model (**Figure 3B**; **Supplementary Figure 4A**).

Replacing attention with mean pooling also impaired prediction, increasing DE MMD@20 by 4.04% and DE MSE@20 by 5.16%, while decreasing DE Pearson delta@20 by 1.80%. These results support the contributions of both cell-level representation learning and attention-based aggregation to predicting perturbation-responsive expression changes and distributions.

### Effects of distributional training and response-aware weighting

We next examined the effects of the training objective and response-aware gene weighting while keeping the full model architecture fixed (**Figure 3C, D; Supplementary Figure 4A**). Replacing the MSE objective with the energy-based distributional objective reduced DE MMD@20 from 0.3617 to 0.3469 under uniform weighting and from 0.3520 to 0.3421 under response-aware weighting (**Figure 3C**). DE Pearson delta@20 also increased under both weighting schemes (**Figure 3D**). Together, these results indicate that distributional training can improve agreement with observed responsive-gene expression distributions and better capture the pattern of perturbation-induced expression changes.

Response-aware weighting provided additional improvements in DE MMD@20 and DE Pearson delta@20 under both training objectives (**Figure 3C, D**). Under MSE training, weighting reduced DE MMD@20 from 0.3617 to 0.3520 and increased DE Pearson delta@20 from 0.6530 to 0.6777. Under energy-based training, the improvements were smaller: DE MMD@20 decreased from 0.3469 to 0.3421 and DE Pearson delta@20 increased from 0.6758 to 0.6813. These results support the benefits of response-aware weighting for responsive-gene prediction under both training objectives.

Finally, with the energy objective fixed, the complete model improved both DE metrics relative to the model without cell-level encoding and with uniform weighting (**Supplementary Figure 4B, C**). With response-aware weighting fixed, combining cell-level encoding with distributional training reduced DE MMD@20 by 17.7%, while increasing DE Pearson delta@20 by 13.2%, relative to the model without cell-level encoding trained using MSE (**Supplementary Figure 4D, E**). Together, these results support combining cell-level encoding with response-aware distributional training to improve responsive-gene prediction.

### Attention patterns capture perturbation-associated gene programs

Having established that attention-based gene-to-cell aggregation improved predictive performance, we next examined whether the learned attention patterns were associated with biological programs relevant to individual perturbations. We focused on *CDKN1B* perturbation and the dual perturbation *FOXA1+HOXB9* in the Norman dataset (**Figure 3E-H)**. *CDKN1B* encodes the cyclin-dependent kinase inhibitor p27, a regulator of cell-cycle progression with established effects on K562 cell proliferation^17^. *FOXA1* is a pioneer transcription factor whose ectopic expression can induce liver-associated transcriptional programs in K562 cells^18^, whereas *HOXB9* is a homeobox transcription factor reported to be highly expressed in K562 cells^19^.

To identify perturbation-associated changes in attention, we calculated a residual attention score for each gene by subtracting its mean attention across all evaluated perturbations from its attention under the perturbation of interest. This normalization was intended to reduce the contribution of genes that received uniformly high attention across perturbations and to emphasize perturbation-specific attention patterns. We then ranked genes by their residual attention scores and performed preranked gene set enrichment analysis (GSEA) using the Molecular Signatures Database Hallmark gene sets^20^. For each perturbation, we examined the gene sets with the highest normalized enrichment scores (**Figure 3E-F**).

Under *CDKN1B* perturbation, MYC Targets V1, E2F Targets, and G2M Checkpoint were among the most positively enriched Hallmark gene sets (**Figure 3E**). Genes in the E2F Targets gene set generally received attention scores higher or equal to their average scores across perturbations (**Figure 3G**). E2F Targets has a mechanistic connection to p27 through the CDK–RB–E2F regulatory axis^21^, while MYC Targets V1 is consistent with the functional relationship between MYC and p27 in the regulation of cell proliferation^22, 23^.

Under *FOXA1+HOXB9* perturbation, Estrogen Response Early was significantly enriched in the residual attention rankings and achieved the highest score (**Figure 3F**). Similarly, most genes in this gene set received attention scores higher or equal to their average scores across perturbations (**Figure 3H**). This enrichment has documented links to both perturbation targets: FOXA1 facilitates estrogen receptor–dependent transcription in breast cancer cells^24^, while HOXB9 is transcriptionally induced by estrogen in breast cancer and choriocarcinoma cells^25^.

Together, these examples suggest that the gene-to-cell aggregator allocates attention toward biologically relevant gene programs under different perturbations, supporting the biological interpretability of its aggregation patterns.

### K-Nexus prioritizes established and candidate regulators of immune escape

We next investigated whether K-Nexus-predicted transcriptional responses could support the prioritization of perturbations associated with tumor-cell resistance to T-cell-mediated killing. We performed a retrospective analysis of a published single-cell CRISPR screen in a melanoma-T-cell co-culture system, in which perturbation effects on tumor-cell viability were measured experimentally^26^.

We divided the 216 experimentally screened genes into a calibration set of 108 perturbations and a held-out evaluation set of 108 perturbations. For each perturbation, K-Nexus predicted the post-perturbation transcriptomic distribution, which we summarized as KEGG pathway-level features. We trained an elastic net regression model using these features to predict the experimentally measured viability log-fold changes in the calibration set. The fitted model was then applied, without further training, to the 108 held-out perturbations to evaluate predictive performance and prioritize candidate regulators of resistance to T-cell-mediated killing (**Figure 4A**). To determine whether the prioritized perturbations represented distinct transcriptional response programs, we clustered all 216 perturbations into four groups based on their predicted transcriptional responses and examined the cluster assignments of the 108 held-out perturbations (**Supplementary Figure 5**).

**Figure 4.**
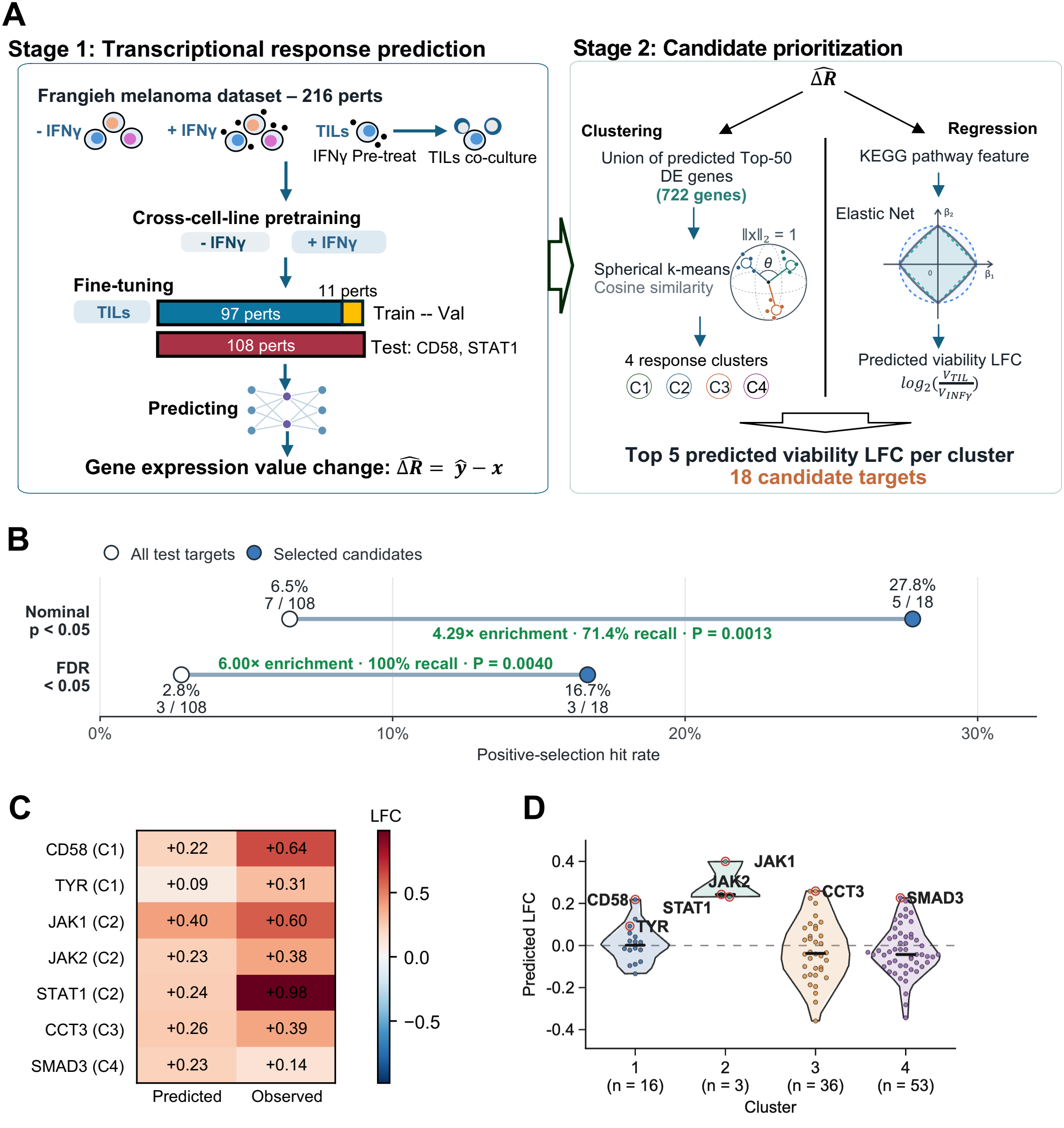
K-Nexus-based immune-escape target prioritization. A, Overview of the candidate selection workflow. K-Nexus was pretrained on untreated and interferon-gamma (IFNγ)-treated conditions and subsequently fine-tuned on the IFNγ+tumor-infiltrating lymphocyte (TIL) co-culture condition. Among 216 perturbations, 108 were used for training and validation, and the remaining 108 were held out for evaluation. The perturbation-induced expression changes under TIL co-culture (Δ*R̂*) were used for two parallel analyses. First, perturbations were grouped into four clusters by spherical k-means based on cosine similarity, using the union of predicted top-50 differentially expressed (DE) genes. Second, Kyoto Encyclopedia of Genes and Genomes (KEGG) pathway features were extracted from predicted transcriptional responses and used in Elastic net to estimate viability log2 fold changes (LFCs). The regression model was trained using experimentally measured viability LFCs. Up to five perturbations with the highest predicted viability LFCs were selected from each cluster, yielding 18 candidate targets. **B,** Comparison of experimentally significant positive-selection hit rates between the 18 selected candidates and all 108 held-out perturbations. Significance was assessed using nominal Model-based Analysis of Genome-wide CRISPR/Cas9 Knockout (MAGeCK) p < 0.05 and the more stringent false discovery rate (FDR) threshold of 0.05. Fold enrichment and recall are indicated. **C,** Heatmap of predicted and observed viability LFCs for selected perturbations, including previously reported immune-evasion-associated targets and experimentally significant MAGeCK hits. **D,** Violin–beeswarm plots characterizing the four perturbation clusters, with previously reported immune-evasion-associated targets and experimentally significant MAGeCK hits shown in panel C highlighted.

Among the 108 held-out perturbations, we prioritized up to five candidates with the highest predicted viability LFCs from each cluster. Five of the 18 candidates were nominally significant MAGeCK positive-selection hits (p < 0.05), compared with 7 of the 108 held-out perturbations^26, 27^. This corresponded to a 4.29-fold enrichment in hit rate among prioritized candidates, from 6.5% in the full held-out set to 27.8% in the prioritized set. At an FDR threshold of 0.05, the prioritized set included all significant positive-selection hits in the held-out evaluation set, *JAK1, STAT1* and *CD58*, corresponding to a 6.00-fold enrichment in hit rate (**Figure 4B**).

Cluster 2 prioritized *JAK1*, *JAK2*, and *STAT1*, which participate in IFNγ signaling. Disruption of these genes can impair tumor-cell responses to interferon. In contrast, *TYR* and *CD58* were assigned to cluster 1 (**Figure 4C-D**). *CD58* loss can impair interactions between tumor cells and immune effector cells, a mechanism distinct from the canonical IFNγ–JAK/STAT pathway^26^.

Separating these genes into different clusters indicates that the K-Nexus-derived features distinguished multiple transcriptional response patterns among the prioritized perturbations.

In addition to recovering established regulators, K-Nexus prioritized *CCT3* as the top-ranked candidate in cluster 3 (**Figure 4C-D**). *CCT3* encodes a subunit of the chaperonin-containing TCP1 (CCT) complex, which supports the folding of cytoskeletal and regulatory proteins^28^. Previous experiments showed that combined deletion of *CCT3* and *CCT8* reduced T-cell-mediated killing of murine B16F10 melanoma cells^29^. These findings motivate testing whether CCT3-dependent protein homeostasis influences melanoma susceptibility to T-cell killing.

Together, these findings show that K-Nexus-derived transcriptional features can support exploratory prioritization of immune-evasion-associated perturbations. The analysis recovered established regulators linked to distinct response programs and nominated *CCT3* as a candidate for prospective functional validation.

## Discussion

K-Nexus addresses two central challenges in single-cell perturbation-response prediction: the sparsity of biologically informative expression changes and the heterogeneity of unpaired cellular responses. Across six single-cell perturbation datasets, K-Nexus achieves strong overall performance across the evaluated metrics, with its largest and most consistent gains in DE MMD@20. These results indicate that K-Nexus more accurately recovers the expression distributions of perturbation-responsive genes for conditions excluded from training, without compromising performance on other evaluation metrics. By contrast, improvements in full-transcriptome metrics were less uniform, supporting the premise that transcriptome-wide evaluation can be dominated by the large number of genes that change little following perturbation. The low-dimensional embeddings provided qualitative illustrations consistent with the quantitative results, with K-Nexus predictions more closely overlapping experimentally observed perturbed-cell populations in the examples shown. Because such projections can distort high-dimensional relationships, however, the distributional metrics provide the primary evidence for improved recovery of post-perturbation states.

A central feature of K-Nexus is its hierarchical organization of perturbation information from genes to cells. Rather than treating genes as independent prediction units or reducing cellular responses to an average profile, K-Nexus first constructs perturbation-conditioned gene representations and then integrates them into cell-level representations. Ablation analyses showed that both the hierarchical architecture and training strategy contributed to performance. Distributional training improved recovery of perturbation-responsive expression distributions, while response-aware weighting provided additional gains. The complete configuration combining distributional training, response-aware weighting and cell-level encoding achieved the strongest overall results. Attention patterns were also associated with biologically concordant programs, including cell-cycle pathways under *CDKN1B* perturbation and early estrogen response under *FOXA1+HOXB9* perturbation. Together, these findings suggest that K-Nexus benefits from integrating perturbation-conditioned gene representations at the cell level while emphasizing responsive genes during distributional training.

Beyond predicting unseen perturbations, K-Nexus supported adaptation to a previously unseen cell line. Adaptation using control cells alone, without access to target-cell-line perturbation responses, achieved superior performance relative to other models, while fine-tuning on limited target-cell-line perturbation data produced further gains. In the retrospective Frangieh melanoma–T-cell co-culture analysis, a downstream viability model based on K-Nexus-derived transcriptional features enriched experimentally supported resistance-associated perturbations among prioritized candidates. The analysis recovered the established immune-evasion regulators *CD58, STAT1* and *JAK1* and nominated *CCT3* for prospective validation, illustrating the potential of predicted transcriptional responses to support downstream biological prioritization beyond expression-level evaluation.

Several limitations remain. K-Nexus relies on Gene Ontology annotations, whose coverage and quality may affect the learned perturbation representations. Moreover, the immune-evasion analysis was retrospective, and it remains unclear that the association of *CCT3* reflects altered susceptibility to T-cell-mediated killing, general tumor-cell fitness, or both. Future work should therefore validate candidate regulators in perturbation experiments with and without immune-cell exposure and explore alternative biological graphs to improve perturbation representation learning.

## Methods

### Problem formulation

We formulate unseen perturbation response prediction as a mapping from an unperturbed control cell and a perturbation condition to the corresponding post-perturbation gene expression. Let *x_c_* ∈ ℝ*^G^* denote the expression vector of control cell *c*, and let *y_c_*^(*p*)^ ∈ ℝ*^G^* denote its expression under perturbation *p*, where *G* is the number of genes. We learn a function

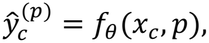

where *ŷ_c_*^(*p*)^ is the predicted perturbed expression. In the unseen perturbation setting, the model is trained on observed perturbations P_train_ and evaluated on held-out perturbations P_test_, with P_train_ ∩ P_test_ = ∅. This setting evaluates the model’s ability to generalize to perturbations not observed during training.

### Overall framework

The overall K-Nexus framework is illustrated in **Figure 1B**. The model follows a perturbation-conditioned gene-to-cell prediction pipeline. First, a graph-based gene encoder integrates perturbation embeddings with gene representations and prior biological knowledge. An attention-based cell encoder then combines these representations with cell-specific expression information to construct a compact cell-level embedding. Finally, a decoder predicts the post-perturbation gene expression from the cell embedding and the control expression. Because CRISPR perturbations can directly alter the expression of targeted genes, K-Nexus further refines their predicted expression. The model is optimized using a group-based distributional loss with increased emphasis on perturbation-responsive genes. Additional implementation details are provided in the Supplementary Methods.

### Perturbation-conditioned gene encoder

The graph-based perturbation-conditioned gene encoder consists of three stages. First, learnable gene embeddings and perturbation embeddings are initialized, and a Gene Ontology (GO)-based graph is used to refine the perturbation representations. Second, a gated fusion module integrates the perturbation embedding with each gene embedding. Third, a prior knowledge-guided gene graph encoder incorporates transcriptional regulatory interactions into the fused representations.

### Gene and perturbation encoding

We initialize learnable embeddings for each gene *g_i_* and perturbation *p*. To incorporate functional similarities between perturbations, we refine the perturbation embeddings through message passing on a GO-based perturbation graph 𝒢_pert_. The embeddings are defined as

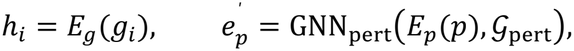

where *E*_g_ and *E_p_* denote the learnable gene and perturbation embedding layers, respectively, and

*e_p_*^′^ is the graph-refined perturbation embedding. Both embeddings have dimension *d*. Details of GO-based graph construction are provided in the Supplementary Methods.

### Gene-perturbation fusion

We fuse the graph-refined perturbation embedding with each gene embedding to construct perturbation-conditioned gene representations. Since perturbations can affect genes beyond their direct targets, the perturbation representation is incorporated into all gene embeddings. A learnable gated fusion module adaptively balances gene-specific and perturbation-specific information:

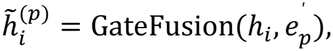

where *h̃_i_*^(*p*)^ denotes the perturbation-conditioned representation of gene *g_i_*. The detailed gating formulation is provided in the Supplementary Methods.

### Prior knowledge-guided gene graph encoder

The perturbation-conditioned gene representations are further refined using a transcription factor (TF)-target regulatory graph constructed from DoRothEA^30^ and CollecTRI^31^. Let *H̃*^(*p*)^ denote the matrix of fused gene representations. The graph-refined representations are computed as

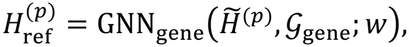

where 𝒢_gene_ denotes the TF-target regulatory graph, and *w* represents learnable edge weights initialized from prior regulatory signs. The resulting *H*_ref_^(*p*)^ contains perturbation-conditioned gene representations enriched with regulatory information.

### Attention-Based Cell Encoder

Before cell-level aggregation, we modulate each graph-refined gene representation by its control-state expression value:

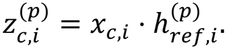

The resulting gene representations are aggregated using a multi-head attention cell encoder with *K* attention heads:

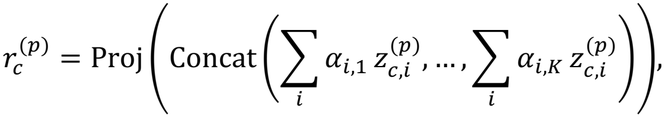

where *k* ∈ {1, … , *K*} indexes the attention head, *α_i_*_,*k*_ = softmax*_i_*(*f_k_*(*z*_*c*,*i*_^(*p*)^)) denotes the attention weight assigned to gene *g_i_* by head *k*, and *f_k_*(⋅) is a learnable scoring function.

### Decoder

The cell-level perturbation representation is passed through a four-layer multilayer perceptron (MLP) decoder to predict the perturbation-responsive expression change. We use a residual prediction strategy, where the predicted change is added to the basal control expression:

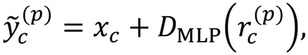

where *x_c_* is the basal control expression of cell *c*, *r_c_*^(*p*)^ is the cell-level perturbation representation, and *D*_MLP_(⋅) denotes the decoder.

The residual prediction is further passed through a bottleneck refinement block, which first projects the gene expression vector to a lower-dimensional space and then maps it back to the original gene dimension:

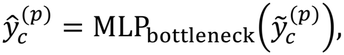

This bottleneck structure reduces the degrees of freedom of the decoder output. It can help suppress noisy gene-wise fluctuations while preserving the dominant perturbation-responsive expression changes.

To account for the direct effects of perturbations on their target genes, we further refine the predicted expression of these genes using their learned embeddings, basal expression and decoder predictions (Supplementary Methods).

### Training Objective

To reduce the effect of cell-to-cell biological heterogeneity, we adopt a group-based training strategy. Instead of comparing randomly paired individual cells, we group cells under the same perturbation condition and compare the predicted and observed cell distributions. The assumption is that cells under the same perturbation are sampled from the same underlying response distribution. Therefore, we train the model by minimizing the distributional difference between the predicted and true cell groups using SamplesLoss^32^.

We further increase the contribution of genes that show larger perturbation-responsive changes when calculating the loss. This prevents strongly responsive genes from being overwhelmed by the much larger number of genes with little or no change.

Under perturbation *p*, for each gene *g*, we compute the perturbation-induced change as:

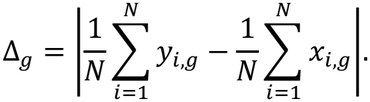

where *N* denotes the predefined cell group size used during training. The gene weight is then defined as:

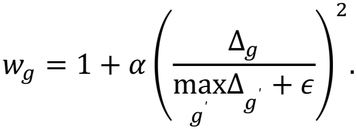

where *α* controls the weighting strength and *ϵ* is a small constant for numerical stability. This design increases the contribution of highly responsive genes while maintaining a minimum weight of 1 for all genes. The final training objective is:

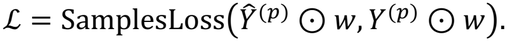

This objective emphasizes genes that drive the control-to-perturbation shift, ensuring that distribution matching is aligned with biologically meaningful response signals rather than dominated by non-responsive genes.

### Immune-escape target prioritization

We analyzed 216 perturbation targets from the interferon-gamma (IFNγ)+tumor-infiltrating lymphocyte (TIL) co-culture condition. For K-Nexus fine-tuning, 97 targets were assigned to training, 11 to validation, and 108 to the held-out test set, corresponding to a 50% TIL-calibration setting.

As illustrated in **Figure 4A**, we used K-Nexus-predicted expression changes (Δ*R̂*) for two downstream analyses. First, we applied spherical *k*-means^33^ to cluster perturbations based on the cosine similarity of their predicted transcriptional responses. The analysis used the union of the top 50 predicted differentially expressed genes per perturbation, with four clusters selected as an exploratory resolution.

Second, we extracted separate upregulated and downregulated KEGG^34^ pathway features from Δ*R̂* and removed constant and highly correlated features to reduce redundancy. We trained an elastic net regression model using features derived from K-Nexus predictions and experimentally measured viability log_2_ fold changes (LFCs) from the IFNγ+TIL versus IFNγ-alone screen. The final regression model was fitted on all 108 calibration targets (97 training and 11 validation targets) and evaluated on the 108 held-out targets.

Within each cluster, we selected up to five held-out perturbations with the highest predicted viability LFCs, yielding 18 candidate targets. Further details of clustering, feature selection, and regression are provided in the Supplementary Methods.

## Acknowledgments

R.K. acknowledges research support from the University of Texas Medical Branch (UTMB) and UT MD Anderson Cancer Center.

## Author contributions

Z.Z., B.L., and R.K. conceived and designed the study. Z.Z. implemented the model. Z.Z. and B.L. performed the computational analyses. B.L., A.S. and R.K. supervised the study. R.K. provided resources. All authors reviewed and edited the manuscript.

## Data and materials availability

The source code for K-Nexus will be made publicly available. Code and reproducibility materials will be made available to reviewers through Code Ocean during peer review. All datasets analyzed in this study are publicly available through the original publications cited in the manuscript.

