## Supplementary Information for "K-Nexus predicts perturbation-responsive single-cell expression distributions through gene-to-cell AI modeling"

### Supplementary Figures

#### Supplementary Figure 1

**A**

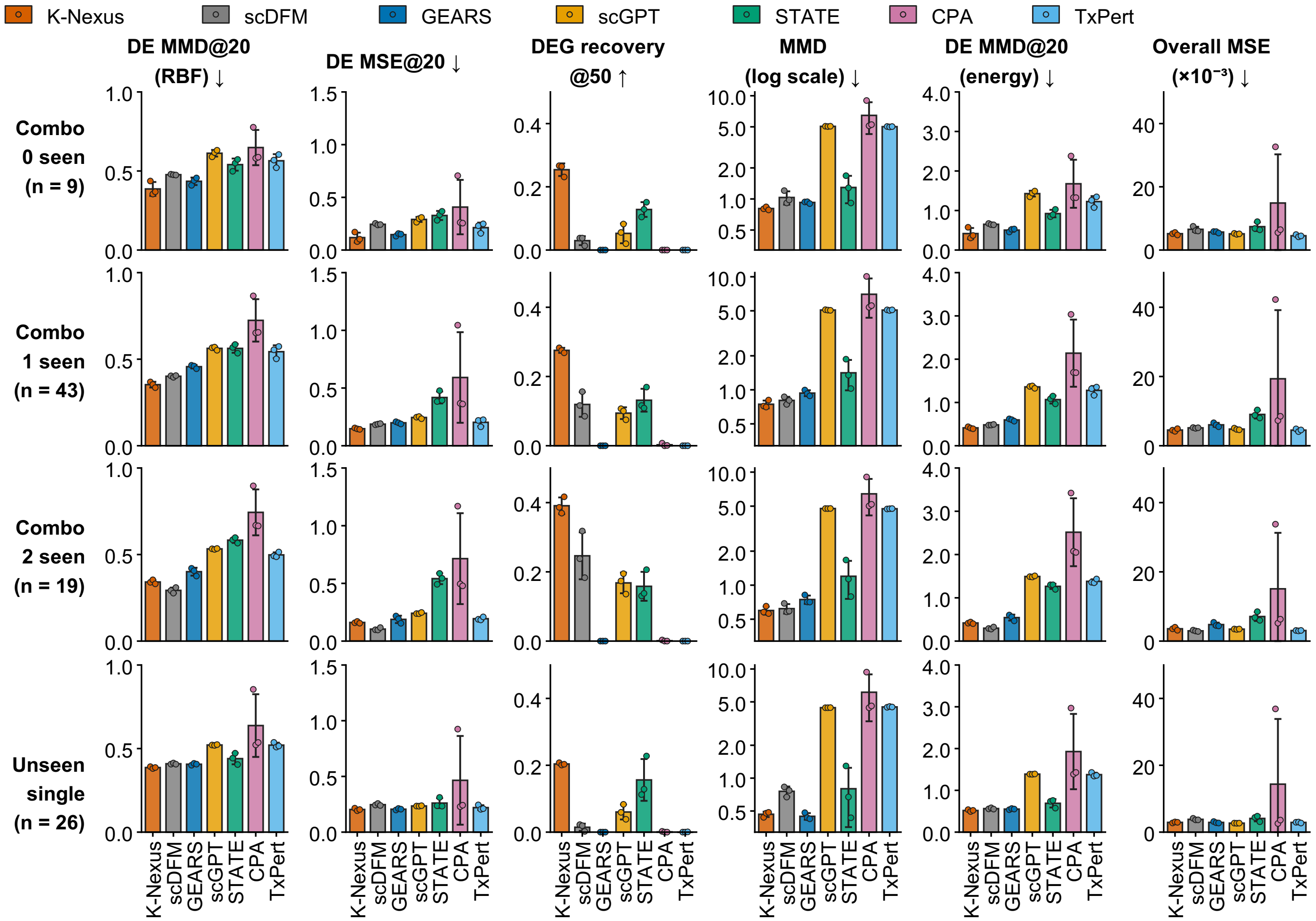


**B**

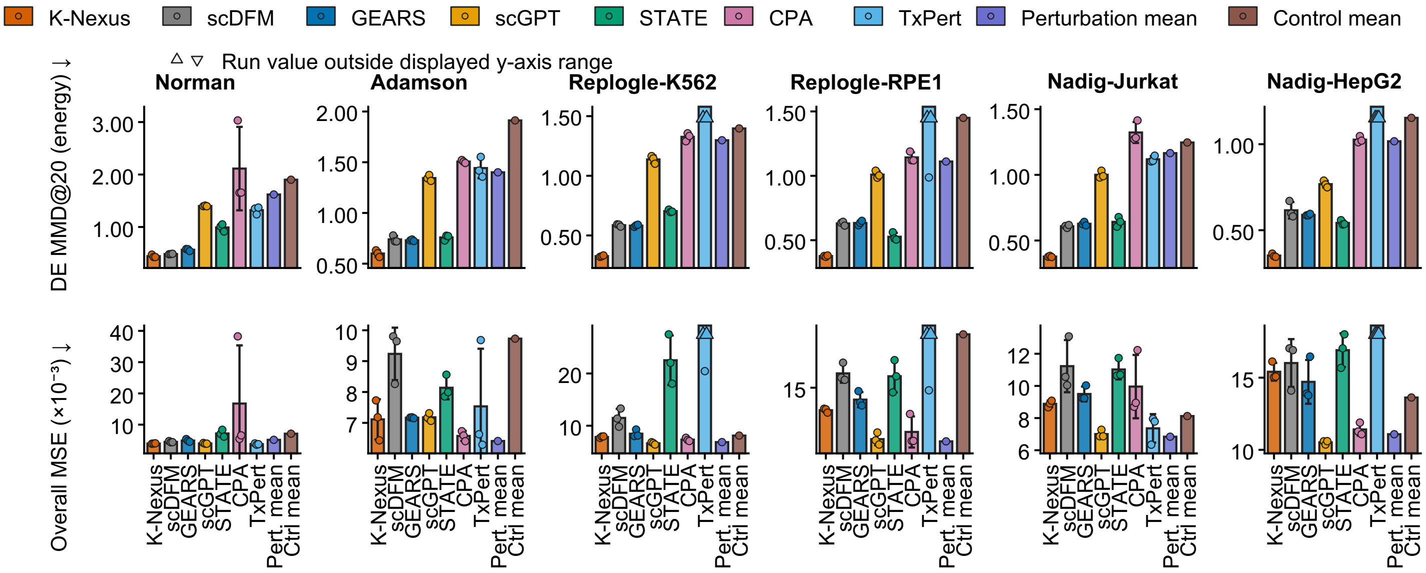

### Supplementary Figure 2

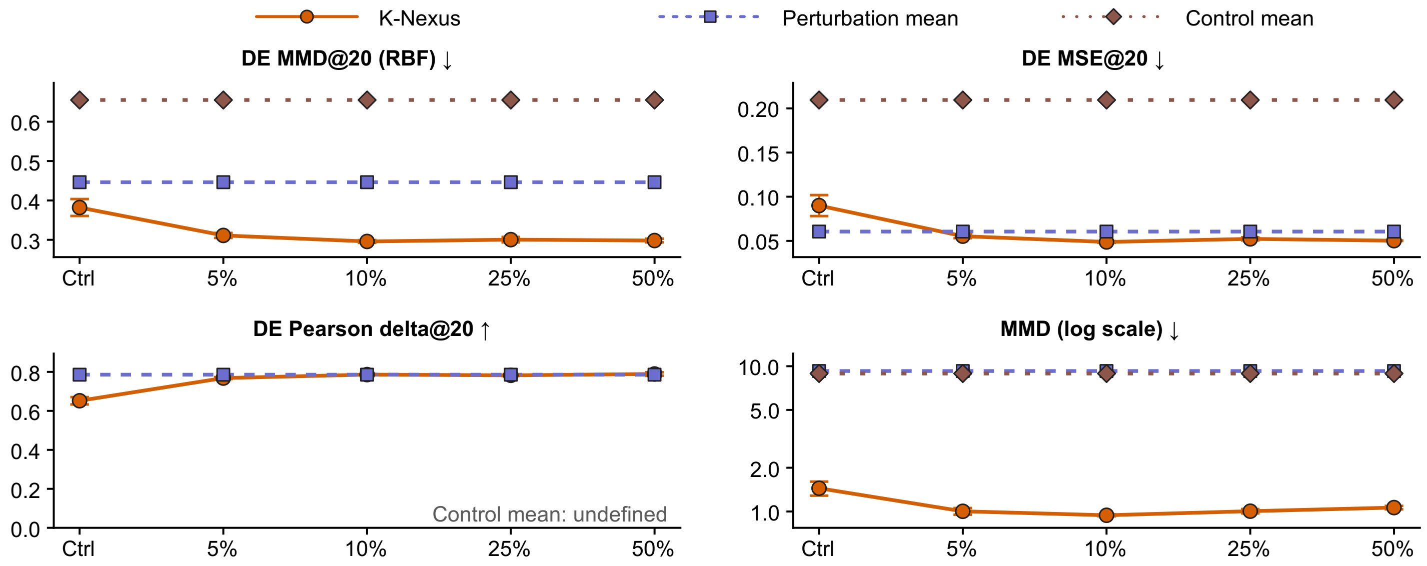

### Supplementary Figure 3

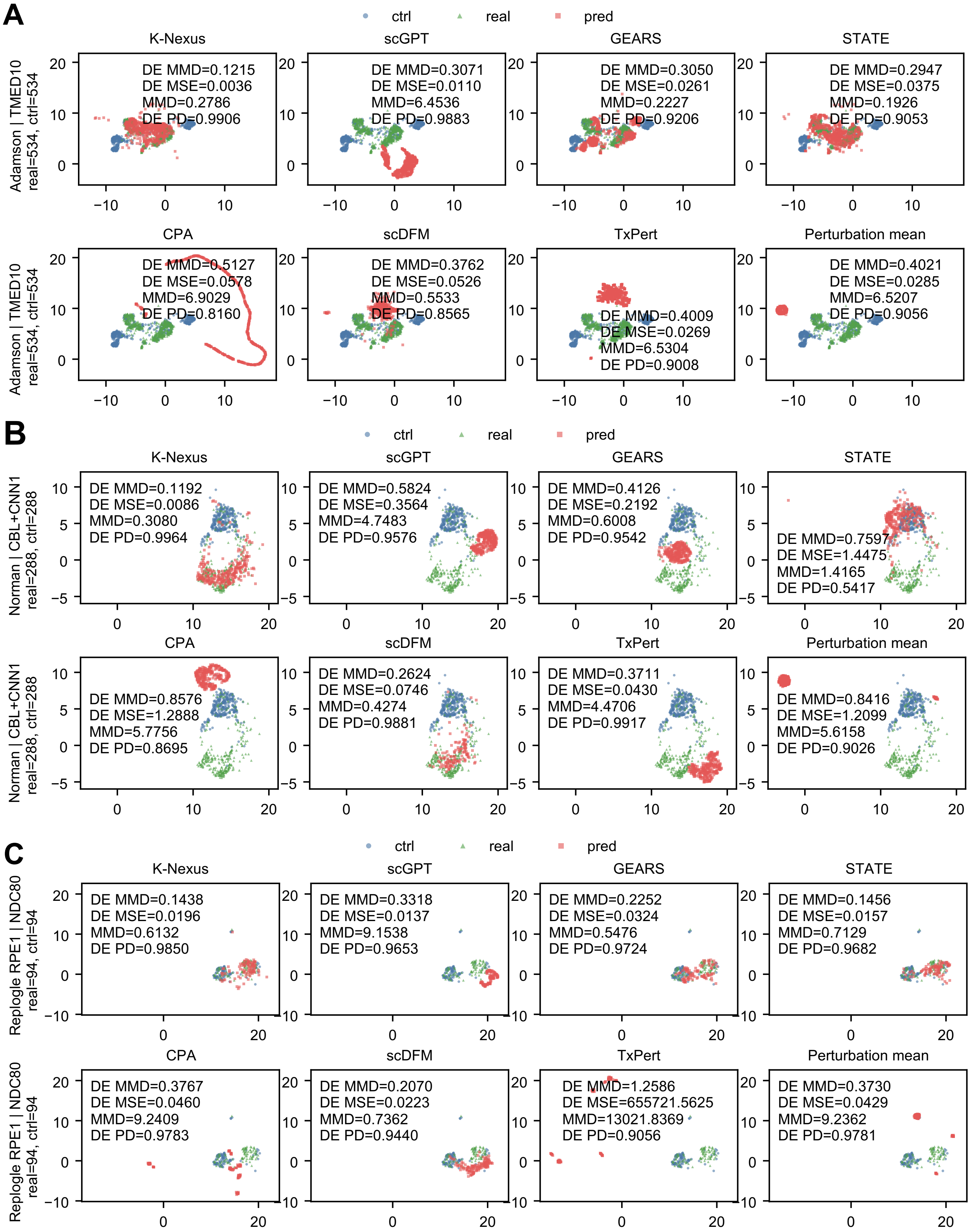

### Supplementary Figure 4

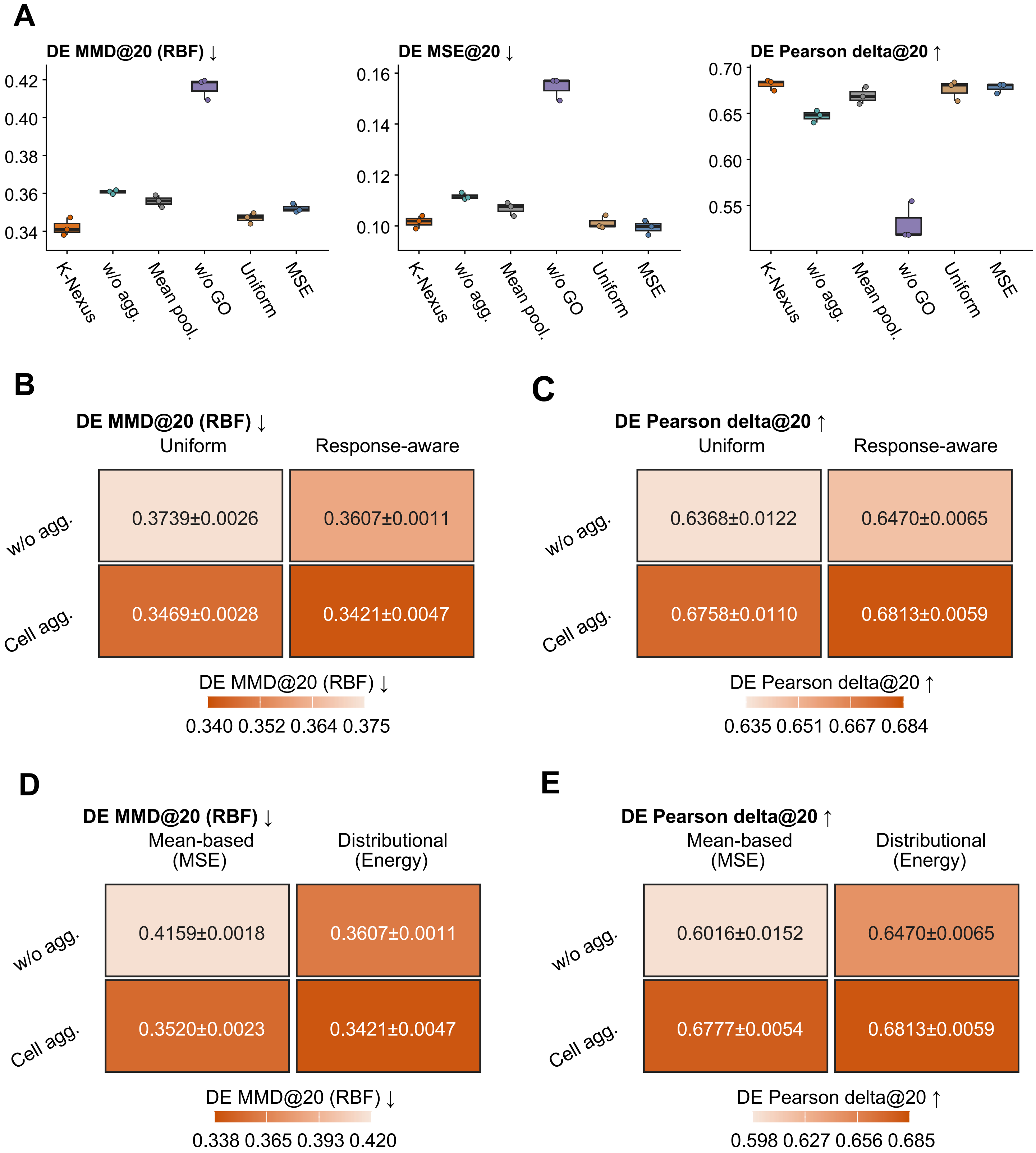

### Supplementary Figure 5

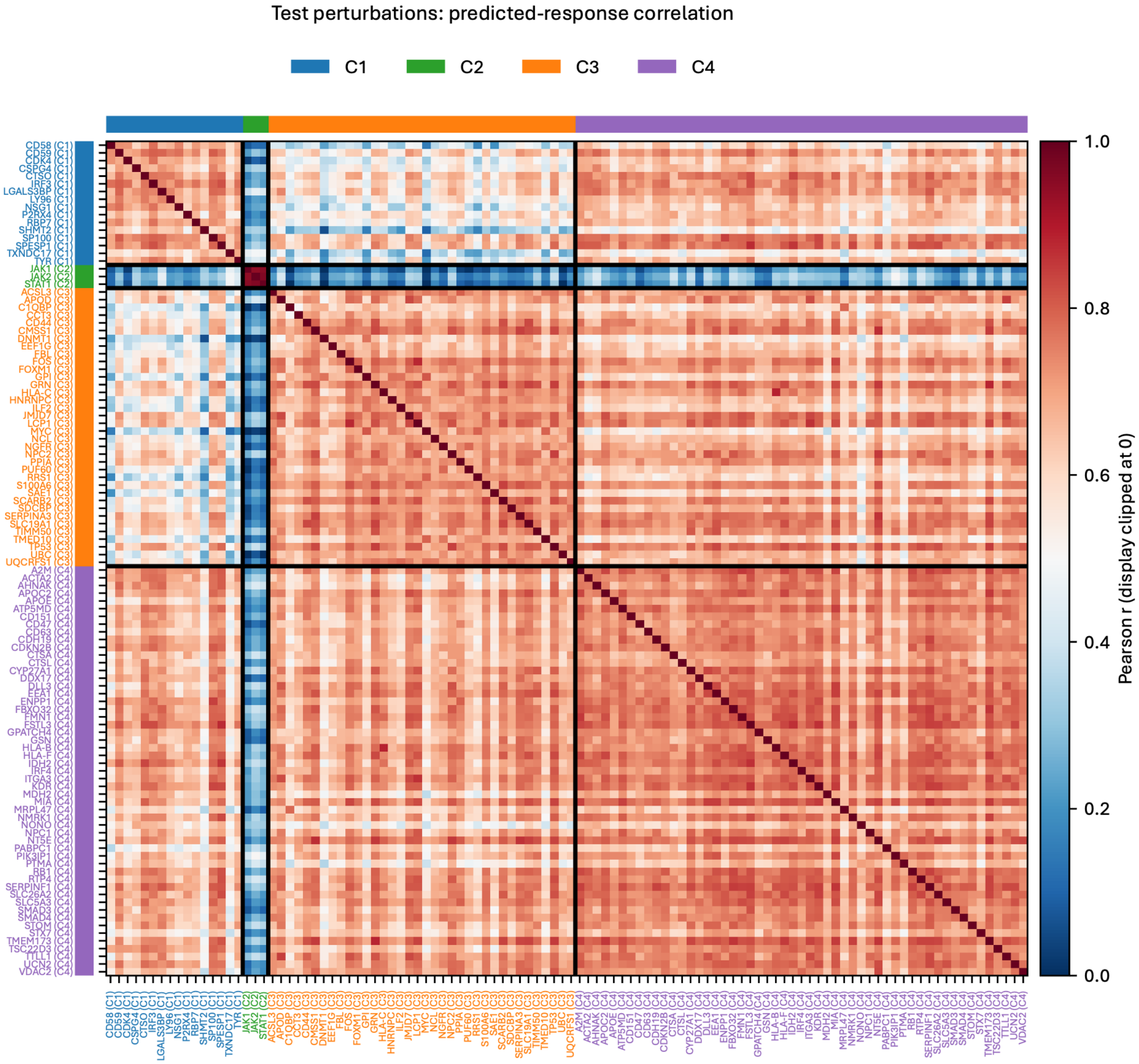

### Supplementary figure legends:

**Supplementary Figure 1. Additional benchmark and performance on Norman perturbation subgroups.** **A**, Double perturbations are grouped as combo 0-seen (n = 9), combo 1-seen (n = 43), or combo 2-seen (n = 19) according to whether zero, one, or both constituent single-gene perturbations occur in the training set; unseen single perturbations are shown separately (n = 26). K-Nexus, scDFM, GEARS, scGPT, STATE, CPA, and TxPert are compared using radial basis function (RBF)-kernel maximum mean discrepancy over the top 20 differentially expressed genes (DE MMD@20), mean squared error over the top 20 differentially expressed genes (DE MSE@20), differentially expressed gene (DEG) Recovery@50, overall MMD, energy-kernel DE MMD@20, and overall MSE. **B**, Comparison of K-Nexus, scDFM, GEARS, scGPT, STATE, CPA, TxPert, and the perturbation-mean baseline across Norman, Adamson, Replogle-K562, Replogle-RPE1, Nadig-Jurkat, and Nadig-HepG2 using energy-kernel DE MMD@20 and overall MSE. Individual run values are overlaid; triangles mark values outside the displayed y-axis range.

**Supplementary Figure 2. Cross-cell-line transfer metrics.** Comparison of K-Nexus with the perturbation-mean and control-mean baselines after control-only fine-tuning or fine-tuning with 5%, 10%, 25%, or 50% of K562 perturbations. Metrics are radial basis function (RBF)-kernel maximum mean discrepancy over the top 20 differentially expressed genes (DE MMD@20), mean squared error over the top 20 differentially expressed genes (DE MSE@20), differentially expressed gene (DEG) Recovery@50, and overall MMD.

**Supplementary Figure 3. Additional uniform manifold approximation and projection (UMAP) comparisons of predicted perturbation responses.** (**A**) Adamson *TMED10*, (**B**) Norman *CBL+CNN1*, and (**C**) Replogle RPE1 *NDC80*. For each perturbation, UMAP embeddings compare control cells, real perturbed cells, and predictions from K-Nexus, scGPT, GEARS, STATE, CPA, scDFM, TxPert, and the perturbation-mean baseline. Maximum mean discrepancy over differentially expressed genes (DE MMD), mean squared error over differentially expressed genes (DE MSE), overall MMD, and Pearson Delta (PD) are reported for each method.

**Supplementary Figure 4. Ablation studies of K-Nexus architecture and training-objective strategies. A,** Box plots comparing DE MMD@20 computed using a radial basis function (RBF) kernel, DE MSE@20 and DE Pearson delta@20 for the full K-Nexus model and five architectural or training variants: removal of cell-level aggregation (w/o agg.), replacement of attention-based aggregation with mean pooling (Mean pool.), removal of the Gene Ontology graph (w/o GO), use of uniform rather than response-aware gene weighting (Uniform), and use of a mean-based MSE rather than an energy-based distributional loss (MSE). Results are shown for Replogle-K562. Each point represents one independent training seed (n=3 per configuration). Boxes show the median and interquartile range, with whiskers extending to 1.5 times the interquartile range. **B,C,** Factorial ablation of cell-level aggregation and the gene-weighting scheme within the training objective (uniform versus response-aware), evaluated using DE MMD@20 (RBF) (**B**) and DE Pearson delta@20 (**C**). **D,E,** Factorial ablation of cell-level aggregation and the loss formulation within the training objective (mean-based MSE versus distributional energy), evaluated using DE MMD@20 (RBF) (**D**) and DE Pearson delta@20 (**E**).

Each heatmap cell reports the mean ± s.d. across three independent training seeds. Lower DE MMD@20 and DE MSE@20 values indicate better performance, whereas higher DE Pearson delta@20 values indicate better performance.

**Supplementary Figure 5. Predicted perturbation-response clusters.** Pairwise Pearson correlations among predicted tumor-infiltrating lymphocyte (TIL)-specific perturbation-effect profiles for 108 held-out test perturbations, calculated across 722 clustering genes. Perturbations are ordered by their spherical k-means assignments; label colors and black dividers indicate the four clusters.

### Supplementary Tables

Supplementary Table 1: Dataset split statistics. For Replogle, perturbations are reported as targeted genes. For Norman and Adamson, perturbations are reported as perturbation conditions.

| Dataset | Split | Cells | Perturbations |
| --- | --- | --- | --- |
| Norman | Train | 49,849 | 108 |
| | Validation | 10,754 | 26 |
| | Test | 28,754 | 97 |
| | Total | 89,357 | 231 |
| Adamson | Train | 52,730 | 55 |
| | Validation | 3,428 | 6 |
| | Test | 9,741 | 21 |
| | Total | 65,899 | 82 |
| K562 | Train | 111,369 | 725 |
| | Validation | 11,149 | 81 |
| | Test | 39,460 | 269 |
| | Total | 161,978 | 1,075 |
| RPE1 | Train | 105,883 | 996 |
| | Validation | 12,527 | 111 |
| | Test | 41,705 | 369 |
| | Total | 160,115 | 1,476 |
| HepG2 | Train | 62,524 | 940 |
| | Validation | 6,362 | 105 |
| | Test | 21,553 | 349 |
| | Total | 90,439 | 1,394 |
| Jurkat | Train | 104,325 | 896 |
| | Validation | 10,934 | 100 |
| | Test | 33,878 | 332 |
| | Total | 149,137 | 1,328 |

Supplementary Table 2: Single and dual perturbation counts in the Norman dataset split. The training set total includes one additional control condition.

| Split | Single | Dual | Total |
|---|---|---|---|
| Train | 68 | 39 | 108 |
| Validation | 8 | 18 | 26 |
| Test | 26 | 71 | 97 |

Supplementary Table 3: Subtype counts for test perturbations in the Norman dataset.

| Subtype | Count |
| --- | ---: |
| Unseen single | 26 |
| Combo seen 0 | 9 |
| Combo seen 1 | 43 |
| Combo seen 2 | 19 |

Supplementary Table 4: Training details for K-Nexus.

| Training setting | Value |
| --- | --- |
| Optimizer | AdamW |
| Learning rate | $1\times10^{-4}$ |
| Weight decay | $1\times10^{-5}$ |
| Weighted loss strength $\alpha$ | 50 |
| Numerical stability constant $\epsilon$ | $1\times10-10$ |
| Maximum optimization steps | 250,000 |
| Cell groups per mini- batch | 8 |
| Cells per group | 64 |
| Gradient accumulation steps | 4 |
| Gradient clipping | Max norm =1.0 |

Supplementary Table 5: Model implementation details for K-Nexus.

| Model component / setting | Value |
| --- | --- |
| Gene embedding dimension $d$ | 64 |
| Perturbation embedding dimension $d$ | 64 |
| Dropout rate | 0.1 |
| GO-based perturbation graph encoder $\mathrm{GNN}_{\mathrm{pert}}$ | Gene Ontology (GO)-based perturbation graph encoder; graph neural network (GNN) with 1-layer SGConv |
| Prior knowledge-guided regulatory graph encoder $\mathrm{GNN}_{\mathrm{gene}}$ | Prior knowledge-guided regulatory graph encoder; graph neural network (GNN) with 1-layer GATv2Conv |
| Regulatory graph $\mathrm{G}_{\mathrm{gn}}$ source | DoRothEA and CollecTRI |
| Regulatory graph update | Learnable attention-based edge weighting |
| Number of attention heads $K$ | 8 |
| Attention score MLP hidden dimension | 128 |
| Cell-level representation dimension | 672 |
| Decoder $D_{\mathrm{MLP}}$ | 4-layer MLP |
| Decoder hidden dimension | 672 |
| Bottleneck refinement block | Linear($G$, $G/8$) – GELU – Linear($G/8$, $G$) |
| Target-gene correction branch | Linear(66 → 32) – GELU – Linear(32 → 1) |

Supplementary Table 6: Cross-seed benchmark comparisons. All comparisons use three matched seed pairs.

| Metric | Dataset | Comparator | P value | Significant |
| --- | --- | --- | --- | --- |
| DE MMD@20 (RBF) | Norman | scDFM | 0.0814 | No |
| DE MMD@20 (RBF) | Adamson | STATE | 0.0084 | Yes |
| DE MMD@20 (RBF) | Replogle-K562 | scDFM | $6.36 \times 10^{-4}$ | Yes |
| DE MMD@20 (RBF) | Replogle-RPE1 | STATE | 0.0184 | Yes |
| DE MMD@20 (RBF) | Nadig-Jurkat | STATE | 0.0028 | Yes |
| DE MMD@20 (RBF) | Nadig-HepG2 | STATE | $2.22 \times 10^{-4}$ | Yes |
| DE MSE@20 | Norman | scDFM | 0.0523 | No |
| DE MSE@20 | Adamson | scGPT | 0.0330 | Yes |
| DE MSE@20 | Replogle-K562 | scGPT | 0.0188 | Yes |
| DE MSE@20 | Replogle-RPE1 | scGPT | 0.0027 | Yes |
| DE MSE@20 | Nadig-Jurkat | scGPT | 0.0102 | Yes |
| DE MSE@20 | Nadig-HepG2 | scGPT | 0.0112 | Yes |
| DE Pearson delta@20 | Norman | TxPert | 0.3867 | No |
| DE Pearson delta@20 | Adamson | scGPT | 0.0265 | Yes |
| DE Pearson delta@20 | Replogle-K562 | scGPT | 0.0203 | Yes |
| DE Pearson delta@20 | Replogle-RPE1 | scGPT | 0.2176 | No |
| DE Pearson delta@20 | Nadig-Jurkat | scGPT | 0.0190 | Yes |
| DEG Recovery@50 | Norman | STATE | 0.0313 | Yes |
| DEG Recovery@50 | Adamson | STATE | 0.0124 | Yes |
| DEG Recovery@50 | Replogle-K562 | scDFM | 0.5604 | No |
| DEG Recovery@50 | Replogle-RPE1 | scDFM | 0.0194 | Yes |
| DEG Recovery@50 | Nadig-HepG2 | GEARS | 0.0076 | Yes |
| MMD | Norman | GEARS | 0.0985 | No |
| MMD | Replogle-K562 | GEARS | 0.4951 | No |
| MMD | Replogle-RPE1 | GEARS | 0.9149 | No |
| MMD | Nadig-Jurkat | GEARS | 0.1371 | No |

Supplementary Table 7: Cross-perturbation benchmark comparisons across shared perturbations.

| Metric | Dataset | Comparator | Shared perts | P value | Significant |
|---|---|---|---|---|---|
| DE MMD@20 (RBF) | Norman | scDFM | 97 | 0.0114 | Yes |
| DE MMD@20 (RBF) | Adamson | STATE | 21 | 0.0011 | Yes |
| DE MMD@20 (RBF) | Replogle-K562 | scDFM | 269 | $1.28 \times 10^{-53}$ | Yes |
| DE MMD@20 (RBF) | Replogle-RPE1 | STATE | 369 | $6.48 \times 10^{-32}$ | Yes |
| DE MMD@20 (RBF) | Nadig-Jurkat | STATE | 332 | $8.91 \times 10^{-45}$ | Yes |
| DE MMD@20 (RBF) | Nadig-HepG2 | STATE | 349 | $1.09 \times 10^{-31}$ | Yes |
| DE MSE@20 | Norman | scDFM | 97 | 0.0163 | Yes |
| DE MSE@20 | Adamson | scGPT | 21 | 0.1646 | No |
| DE MSE@20 | Replogle-K562 | scGPT | 269 | $2.22 \times 10^{-13}$ | Yes |
| DE MSE@20 | Replogle-RPE1 | scGPT | 369 | $2.36 \times 10^{-6}$ | Yes |
| DE MSE@20 | Nadig-Jurkat | scGPT | 332 | $6.31 \times 10^{-9}$ | Yes |
| DE MSE@20 | Nadig-HepG2 | scGPT | 349 | 0.0037 | Yes |
| DE Pearson delta@20 | Norman | TxPert | 97 | 0.2623 | No |
| DE Pearson delta@20 | Adamson | scGPT | 21 | 0.1155 | No |
| DE Pearson delta@20 | Replogle-K562 | scGPT | 269 | $5.03 \times 10^{-12}$ | Yes |
| DE Pearson delta@20 | Replogle-RPE1 | scGPT | 369 | 0.1125 | No |
| DE Pearson delta@20 | Nadig-Jurkat | scGPT | 332 | $9.18 \times 10^{-4}$ | Yes |
| DEG Recovery@50 | Norman | STATE | 97 | $8.47 \times 10^{-15}$ | Yes |
| DEG Recovery@50 | Adamson | STATE | 21 | 0.0205 | Yes |
| DEG Recovery@50 | Replogle-K562 | scDFM | 269 | 0.7793 | No |
| DEG Recovery@50 | Replogle-RPE1 | scDFM | 369 | $8.56 \times 10^{-10}$ | Yes |
| DEG Recovery@50 | Nadig-HepG2 | GEARS | 349 | $1.16 \times 10^{-9}$ | Yes |
| MMD | Norman | GEARS | 97 | $3.76 \times 10^{-4}$ | Yes |
| MMD | Replogle-K562 | GEARS | 269 | 0.0480 | Yes |
| MMD | Replogle-RPE1 | GEARS | 369 | 0.8954 | No |
| MMD | Nadig-Jurkat | GEARS | 332 | 0.0011 | Yes |

Supplementary Table 8: Replogle-K562 branch ablation comparisons across matched seeds. Two-sided paired t-tests; “Yes” requires $P < 0.05$ and lower DE MMD for K-Nexus.

| Dataset | Comparator | K-Nexus | Ablation | Reduction | P value | Significant |
|---|---|---|---|---|---|---|
| Replogle-K562 | w/o agg. | 0.3421 | 0.3607 | 5.18% | 0.0168 | Yes |
| Replogle-K562 | Mean pool. | 0.3421 | 0.3559 | 3.88% | 0.0924 | No |
| Replogle-K562 | w/o GO | 0.3421 | 0.4159 | 17.74% | 0.0063 | Yes |
| Replogle-K562 | Uniform loss | 0.3421 | 0.3469 | 1.41% | 0.1616 | No |
| Replogle-K562 | MSE objective | 0.3421 | 0.3520 | 2.83% | 0.1118 | No |

Supplementary Table 9: Replogle-K562 branch ablation comparisons across shared perturbations.

| Dataset | Comparator | Seeds | Perts | P value | Significant |
| --- | --- | --- | --- | --- | --- |
| Replogle-K562 | w/o agg. | 3 | 269 | $2.65 \times 10^{-9}$ | Yes |
| Replogle-K562 | Mean pool. | 3 | 269 | $1.96 \times 10^{-8}$ | Yes |
| Replogle-K562 | w/o GO | 3 | 269 | $2.83 \times 10^{-24}$ | Yes |
| Replogle-K562 | Uniform loss | 3 | 269 | 0.0472 | Yes |
| Replogle-K562 | MSE objective | 3 | 269 | $1.17 \times 10^{-4}$ | Yes |

### Supplementary Text

#### 1 Dataset and Preprocessing Details

Data preprocessing followed the standard procedure. For each dataset, raw gene expression counts were normalized using `scanpy.pp.normalize_total` and subsequently log-transformed using `scanpy.pp.log1p`. The top 5,000 highly variable genes (HVGs) were identified using `scanpy.pp.highly_variable_genes` with the Seurat flavor. Perturbation target genes that passed quality control were additionally retained regardless of their HVG status. The resulting expression matrix was used as input for all evaluated methods.

**Supplementary Table 1** summarizes the dataset split statistics. For datasets containing only single-gene perturbations, 25% of perturbation conditions were held out for testing, and 10% of the remaining conditions were reserved for validation. For Norman, which contains both single- and double-gene perturbations, a simulation-based splitting strategy was used. Initially, 75% of target genes were assigned to the training pool. Single-gene perturbations targeting the remaining genes and double-gene perturbations involving at least one unseen gene were assigned to the test set. Additionally, 25% of double-gene perturbations involving two genes from the training pool were held out for testing. The remaining perturbations were further divided into training and validation sets using the same simulation-based strategy with a training fraction of 0.9. Perturbation conditions were mutually exclusive across all splits.

Norman is the only dataset in our evaluation that contains both single-gene and dual-gene perturbations. The number of single and dual perturbations in the training, validation, and test sets are reported in **Supplementary Table 2**. For dual perturbations, reversed combinations such as A+B and B+A are counted as the same perturbation. In the test set, dual perturbations can be further categorized into three subtypes according to whether zero, one, or two component perturbations were observed during training, as summarized in **Supplementary Table 3**.

### 2 Metric Definitions

For evaluation, we group cells by perturbation condition, compute each metric separately for every non-control perturbation, and report the average across perturbations. For each non-control perturbation $p$, let $Y^{(p)} \in \mathbb{R}^{\mathbb{N}_{\mathbb{p}} \times \mathbb{G}}$ denote the ground-truth expression matrix and $\widehat{Y^{(p)}} \in \mathbb{R}^{\widehat{\mathbb{N}_{\mathbb{p}}} \times \mathbb{G}}$ denote the predicted expression matrix, where $G$ is the number of genes and $N_p$ is the number of cells under perturbation $p$. We denote their mean expression vectors as

$$\mu_p = \frac{1}{N_p} \sum_{i=1}^{N_p} Y_i^{(p)}, \widehat{\mu_p} = \frac{1}{\widehat{N_p}} \sum_{i=1}^{\widehat{N_p}} \widehat{Y_i^{(p)}}, \mu_p, \widehat{\mu_p} \in \mathbb{R}^{\mathbb{G}}.$$

The control mean expression vector is denoted as $\mu_{\text{ctrl}} \in \mathrm{R}^G$.

DE gene selection. For each perturbation condition p, we select the top 20 differentially expressed (DE) genes, denoted as Dp. DE genes are identified using Scanpy’s rank_genes_groups by comparing perturbed cells against control cells within the same cell type. Genes are ranked by the absolute differential-expression statistic computed by Scanpy’s default t-test implementation, and the top-ranked genes are used to compute DE-focused metrics.

**Mean squared error (MSE).** MSE measures the mean squared error between predicted and ground-truth mean expression across all genes:

$$\text{MSE}(p) = \frac{1}{G} \sum_{g=1}^{G} \left(\widehat{\mu_{p,g}} - \mu_{p,g}\right)^2.$$

**DE MSE.** DE MSE measures the mean squared error between predicted and ground-truth mean expression on the top DE genes:

$$\text{DE MSE}(p) = \frac{1}{\left|\mathcal{D}_{\mathcal{p}}\right|} \sum_{g \in \mathcal{D}_{\mathcal{p}}} \left(\widehat{\mu_{p,g}} - \mu_{p,g}\right)^2.$$

**DE Pearson Delta.** DE Pearson Delta measures the Pearson correlation between predicted and observed perturbation-induced mean expression changes relative to control across the top 20 DE genes:

$$\text{DE Pearson Delta}(p) = \text{Pearson}\left(\widehat{\mu_{p,\mathcal{D}_p}} - \mu_{\text{ctrl},\mathcal{D}_p}, \mu_{p,\mathcal{D}_p} - \mu_{\text{ctrl},\mathcal{D}_p}\right).$$

this metric evaluates whether the model captures the direction and relative magnitude of perturbation-induced changes on the most responsive genes.

**Differentially expressed gene (DEG) recovery.** DEG recovery measures the overlap between the true and predicted DE genes separately for each test perturbation. Ground-truth perturbed cells are compared with control cells and genes are ranked by the absolute t-test score. Predicted perturbed cells are independently compared with control cells and ranked in the same way. The top 50 genes are selected from each ranking, and DEG recovery is computed as:

$$\text{DEG recovery}_p = \frac{|\text{TrueTop}_p \cap \text{PredictedTop}_p|}{|\text{TrueTop}_p|}$$

**Maximum mean discrepancy (MMD).** We measure distributional discrepancy between predicted and ground-truth cell populations using the energy-distance form of MMD. For perturbation $p$, let $\widehat{Y^{(p)}} = \widehat{\{y_i\}_{i=1}^{\widehat{N_p}}}$ and $Y^{(p)} = \{y_j\}_{j=1}^{N_p}$

denote the predicted and ground-truth cell populations. The empirical energy MMD is computed as

$$\text{MMD}_{\text{energy}}(p) = \frac{2}{\widehat{N_p} N_p} \sum_{i=1}^{\widehat{N_p}} \sum_{j=1}^{N_p} \left\| \widehat{y_i} - y_j \right\|_2 - \frac{1}{\widehat{N_p^2}} \sum_{i=1}^{\widehat{N_p}} \sum_{i'=1}^{\widehat{N_p}} \left\| \widehat{y_i} - \widehat{y_{i'}} \right\|_2 - \frac{1}{N_p^2} \sum_{j=1}^{N_p} \sum_{j'=1}^{N_p} \left\| y_j - y_{j'} \right\|_2 .$$

We use this energy-distance form for the full-transcriptome MMD because it avoids choosing a bandwidth parameter and is well suited for comparing high-dimensional gene-expression distributions. In implementation, this corresponds to the energy form of SamplesLoss.

**DE MMD with radial basis function (RBF) and energy kernels.** To evaluate distributional agreement on the most responsive genes, we compute MMD after restricting predicted and ground-truth expression matrices to the top differentially expressed genes for each perturbation. Let $\mathcal{D}_{\mathcal{p}}$ denote the top 20 DE genes for perturbation p. Given predicted cells and ground-truth cells, we define the DE-restricted populations as

$$\widehat{Y_{\mathcal{D}_{\mathcal{p}}}^{(p)}} = \widehat{Y_{:,\mathcal{D}_{\mathcal{p}}}^{(p)}}, \quad Y_{\mathcal{D}_{\mathcal{p}}}^{(p)} = Y_{:,\mathcal{D}_{\mathcal{p}}}^{(p)}.$$

We report two variants of DE MMD: an RBF-kernel version and an energy-distance version.

For the RBF-kernel version, the kernel is defined as

$$k_p(x, y) = \exp\left(-\frac{\|x - y\|_2^2}{2\sigma_p^2}\right),$$

where $\sigma_p^2$ is selected separately for each perturbation using a median heuristic. Specifically, we compute all nonzero pairwise squared Euclidean distances among ground-truth cells in the DE-gene subspace and set $\sigma_p^2$ to their median.

The empirical RBF MMD is then

$$\text{DE MMD}_{\text{RBF}}^2(p) = \frac{1}{\widehat{N_p^2}} \sum_{i=1}^{\widehat{N_p}} \sum_{i'=1}^{\widehat{N_p}} k_p(\widehat{y_i}, \widehat{y_{i'}}) + \frac{1}{N_p^2} \sum_{j=1}^{N_p} \sum_{j'=1}^{N_p} k_p(y_j, y_{j'}) - \frac{2}{\widehat{N_p N_p}} \sum_{i=1}^{\widehat{N_p}} \sum_{j=1}^{N_p} k_p(\widehat{y_i}, y_j),$$

where all vectors are restricted to $\mathcal{D}_{\mathcal{p}}$. We report the square-rooted value

$$\text{DE MMD}_{\text{RBF}}(p) = \sqrt{\max\left(\text{DE MMD}_{\text{RBF}}^2(p), 0\right)}.$$

we also compute an energy-distance version on the same DE-gene subspace:

$$\text{DE MMD}_{\text{energy}}(p) = \frac{2}{\widehat{N_p} N_p} \sum_{i=1}^{\widehat{N_p}} \sum_{j=1}^{N_p} \left\| \widehat{y_i} - y_j \right\|_2 - \frac{1}{\widehat{N_p^2}} \sum_{i=1}^{\widehat{N_p}} \sum_{i'=1}^{\widehat{N_p}} \left\| \widehat{y_i} - \widehat{y_{i'}} \right\|_2 - \frac{1}{N_p^2} \sum_{j=1}^{N_p} \sum_{j'=1}^{N_p} \left\| y_j - y_{j'} \right\|_2 .$$

Again, all expression vectors are restricted to the top DE genes $\mathcal{D}_{\mathcal{p}}$.

We use DE $\text{MMD}_{\text{RBF}}$ as the main DE-level distributional metric because the DE subspace is relatively low-dimensional, making the RBF kernel suitable for capturing local differences in responsive gene distributions. We additionally report DE $\text{MMD}_{\text{energy}}$ in the appendix to verify that the DE-level comparison is not specific to the RBF kernel choice and remains consistent with the energy-distance formulation used for full-transcriptome MMD.

**Aggregation.** All metrics are first computed separately for each non-control perturbation and then averaged across perturbations:

$$\text{Metric} = \frac{1}{|\mathcal{P}|} \sum_{p \in \mathcal{P}} \text{Metric}(p),$$

where P denotes the set of evaluated non-control perturbations.

### 3 Model Architecture Details

#### 3.1 Perturbation-Conditioned Gene Encoder

##### 3.1.1 Gene Ontology (GO) Graph Encoder

To incorporate perturbation similarity, we further refine perturbation embeddings using a GO-based perturbation graph following GEARS. Specifically, genes are connected based on the similarity of their associated GO terms. Let $N_u$ denote the set of GO pathways associated with gene $u$. The similarity between two genes $u$ and $v$ is computed by the Jaccard index:

$$J_{u,v} = \frac{|\mathcal{N}_u \cap \mathcal{N}_v|}{|\mathcal{N}_u \cup \mathcal{N}_v|}$$

For each gene $u$, the top $H_{pert}$ most similar genes are selected to construct the perturbation graph $G_{pert}$.

##### 3.1.2 Prior Knowledge-Guided Gene Graph Encoder

We construct a prior knowledge-guided gene graph using transcription factor (TF)–target regulatory interactions from DoRothEA and CollecTRI. In this graph, each node represents a gene, and an edge is added between gene A and gene B if the databases report a transcriptional regulatory relationship between them. The edge sign is initialized according to the reported regulatory direction: +1 indicates activation and −1 indicates repression.

To allow the model to adapt the strength of each regulatory interaction during training, we parameterize the edge weights as learnable variables initialized from the prior regulatory signs. The perturbation-conditioned gene representations are then propagated through this regulatory graph to incorporate TF-mediated gene–gene interaction information

##### 3.1.3 Gene-Perturbation Fusion

For gene $g_i$ under perturbation $p$, the fused representation is computed as:

$$\widetilde{h_i^{(p)}} = \text{GateFusion}\left(h_i, e_p'\right)$$

Specifically, the gate is computed as:

$$\alpha_i = \sigma\left(W_g h_i + W_p e_p' + b\right)$$

And the fused representation is:

$$\widetilde{h_i^{(p)}} = \alpha_i \odot h_i + (1 - \alpha_i) \odot e_p'$$

Where $h_i$ denotes the gene embedding of gene $g_i$, $e_p'$ denotes the perturbation embedding, $\alpha_i$ is a learnable gate, $\sigma$ is the sigmoid function, and $\odot$ denotes element-wise multiplication.

#### 3.2 Attention-Based Cell Encoder

Before aggregating gene-level representations into a cell-level representation, we inject cell-specific expression information by multiplying each graph-refined gene representation with its corresponding expression value in the control cell.

For cell $c$ with gene expression vector $x_c$, the expression-aware gene representation for gene $g_i$ is computed as:

$$z_{c,i}^{(p)} = x_{c,i} \cdot h_{\text{ref},i}^{(p)}$$

where $x_{c,i}$ is the expression value of gene $g_i$ in cell c, and $h_{\text{ref},i}^{(p)}$ is the graph-refined perturbation-conditioned representation of gene $g_i$.

The resulting set of expression-aware gene representations is then passed to an attention-based cell encoder. We use multi-head attention to assign adaptive weights to genes, allowing the model to emphasize genes that are more informative for the perturbation response.

For each gene representation, a multilayer perceptron (MLP) produces K attention scores, where K is the number of attention heads:

$$s_{c,i} = \mathrm{MLP}_{\mathrm{attn}}\left(z_{c,i}^{(p)}\right),$$

$$s_{c,i} \in \mathbb{R}^{\mathbb{K}}$$

The scores are normalized across genes for each attention head:

$$a_{c,:,k} = \mathrm{softmax}\left(s_{c,:,k}\right)$$

where $(a_{c,i,k})$ denotes the attention weight assigned to gene $(g_i)$ by attention head $(k)$.

Each attention head computes a weighted sum over all gene representations:

$$r_{c,k}^{(p)} = \sum_{i=1}^{G} a_{c,i,k} z_{c,i}^{(p)}$$

The outputs from all attention heads are concatenated and projected to obtain the final cell representation:

$$r_c^{(p)} = \mathrm{Proj}\left(\mathrm{Concat}\left(r_{c,1}^{(p)}, \ldots, r_{c,K}^{(p)}\right)\right)$$

where $(r_c^{(p)})$ is the cell-level representation used by the decoder.

##### 3.3 Target gene refinement

After the bottleneck refinement step, we apply a target-specific residual correction to better model the transcriptional responses of directly perturbed genes. For each cell $c$ and directly perturbed gene $g$, we concatenate its learned gene embedding $\mathbf{h}_g$, basal expression $x_{c,g}$ and decoder prediction $\hat{y}_{c,g}$. A two-layer MLP then predicts a scalar correction

$$\Delta_{c,g} = \text{MLP}_{\text{target}}\left(\left[\mathbf{h}_g \| x_{c,g} \| \hat{y}_{c,g}\right]\right),$$

where $\|$ denotes concatenation. The final expression prediction is given by

$$\hat{y}_{c,g}^{\text{final}} = \begin{cases} \max\left(0, \hat{y}_{c,g} + \Delta_{c,g}\right), & g \in T_p, \\ \hat{y}_{c,g}, & g \notin T_p, \end{cases}$$

where $T_p$ denotes the set of directly perturbed genes present in the modeled expression space. For combinatorial perturbations, the correction is applied separately to each target gene.

### 4 Immune Resistance Target Prioritization

#### 4.1 Elastic-net regression of viability log-fold change (LFC)

For each of the 216 perturbations, we extracted separate upregulated and downregulated Kyoto Encyclopedia of Genes and Genomes (KEGG) pathway features from all eligible predicted-response genes. Pathway-direction features were ranked by their absolute Spearman correlation with measured viability log-fold changes (LFCs). The selected model used the top 50 features selected using training set, Elastic Net alpha = 0.1 and l1-ratio = 0.5. The model was selected using 97 training and 11 validation perturbations, refit on all 108 calibration perturbations, and evaluated on 108 held-out perturbations.

During model selection, we evaluated 10, 20 and 50 pathway-direction features together with Elastic Net alpha values of 0.01 and 0.1 and l1-ratios of 0.1 and 0.5. Features were standardized before fitting. Experimentally measured viability log-fold changes were obtained from the pos|lfc column of Supplementary Table 2k in Frangieh et al. (2021).

#### 4.2 Clustering of predicted perturbation effects

We clustered all 216 predicted perturbation-response profiles using spherical k-means based on cosine similarity over a saved 722-gene union of predicted top-50 differentially expressed (DE) genes. Perturbation-effect vectors were normalized to unit length so that clustering emphasized response direction rather than overall magnitude. Cluster assignments were subsequently restricted to the 108 held-out perturbations for candidate prioritization and visualization.

We used four clusters as an exploratory finer-resolution representation. The clustering results are shown in **Supplementary Figure 5**.

### 5 Additional Evaluation Metrics

Additional evaluation metrics are reported in **Supplementary Figure 1B**, which compares energy-distance DE MMD@20 and overall MSE across the six datasets. **Supplementary Figure 2** compares K-Nexus with the perturbation-mean and control-mean baselines in the cross-cell-line setting.

### 6 Perturbation Type Analysis

Subgroup performance on the Norman dataset is shown in **Supplementary Figure 1A**. Double perturbations are categorized as combo 0-seen, 1-seen or 2-seen according to whether neither, one or both constituent single-gene perturbations appear in the training set; unseen single perturbations are shown separately.

### 7 Additional Quantitative Results

**Supplementary Figure 3** presents additional Uniform Manifold Approximation and Projection (UMAP) case studies, including a dual-perturbation example in panel B. DE MMD generally agrees with the visual correspondence between K-Nexus predictions and ground-truth cells in the UMAP embeddings.

### 8 Additional Ablation Results

**Supplementary Figure 4** presents additional Replogle-K562 branch ablations. Panel A compares the full model with removal of cell-level aggregation, mean pooling, removal of the Gene Ontology graph, uniform loss weighting and a mean-based MSE objective using DE MMD@20 (RBF), DE MSE@20 and DE Pearson delta@20. Panels B-E show factorial ablations of cell-level aggregation, gene weighting and objective choice using three independent seeds and 269 shared perturbations. All heatmap cells report mean ± standard deviation (s.d.).

### 9 Statistical Analysis

**Supplementary Tables 6-9** summarize the statistical analyses. **Tables 6 and 7** compare K-Nexus with the best-performing competing model for each available dataset-metric combination across five metrics: DE MMD@20 (RBF), DE MSE@20, DE Pearson delta@20, DEG Recovery@50 and overall MMD. **Table 6** reports two-sided paired t-tests across three matched training seeds. **Table 7** reports two-sided paired t-tests across shared perturbations after averaging each model score across the three seeds for each perturbation. **Tables 8 and 9** compare the full K-Nexus model with five Replogle-K562 branch ablations using DE MMD@20 (RBF). **Table 8** reports tests across matched seeds, whereas **Table 9** reports tests across shared perturbations after averaging the paired differences across seeds. All reported P values are two-sided.
